# Antibodies arrest dengue virus serotype 2 fusion at the pre-hemifusion stage: Insights from a unified kinetic model

**DOI:** 10.64898/2026.12.09.772784

**Authors:** Kamal K. Sharma, Shiwen Zhu, Janice Lian Hui Min, Paul A Macary, Thorsten Wohland

**Affiliations:** Centre for Bioimaging Sciences, National University of Singapore, 14 Science Drive 4, Singapore 117557, Singapore; Department of Biological Sciences, National University of Singapore, 14 Science Drive 4, Singapore 117543, Singapore; Institute for Digital Molecular Analytics and Science, Nanyang Technological University, 59 Nanyang Dr, Singapore 636921, Singapore; Department of Microbiology and Immunology, National University of Singapore, 5 Science Drive 2 Block MD4, Singapore 117545, Singapore; Department of Chemistry, National University of Singapore, 3 Science Drive 3, Singapore 117543, Singapore

## Abstract

Despite extensive research, dengue virus remains a major unaddressed global health burden, with no approved broadly effective antiviral therapy. Progress in developing treatments has been limited, in part, by incomplete mechanistic understanding of the infection process. Antibody-based approaches are promising but show limited efficacy, as their mechanisms of action are poorly resolved, hindering rational antibody engineering. Here, we combine single-particle and bulk measurements to develop a unified kinetic model of dengue virus serotype 2 (DV2) fusion with late endosome-mimicking liposomes. The model resolves three pre-hemifusion steps, two kinetically distinct hemifusion pathways, a single rate-limiting pore-formation step, and a reversible off-pathway state that diverts particles from fusion. Of six antibodies tested, most slowed pre-hemifusion transitions and increased the non-fusing fraction by restricting envelope-protein flexibility. Antibodies can thus be classified mechanistically by the fusion steps they perturb rather than by neutralization alone, guiding therapeutic and vaccine design.

## INTRODUCTION

Membrane fusion is both an essential and mechanistically complex process that underlies the entry of enveloped viruses into host cells, a required step for productive infection and replication. Dengue virus (DENV), an enveloped flavivirus, employs a highly regulated fusion mechanism driven by its surface envelope glycoprotein (E), a class II fusion protein that couples low-pH sensing with large-scale conformational rearrangements to mediate membrane merger ^1^. Upon exposure to the acidic environment of the late endosome, the E protein undergoes a profound quaternary conformational rearrangement from a pre-fusion dimer lying flat on the virion surface to an extended post-fusion trimer in which hydrophobic fusion loops at the tips of domain II insert into the host membrane ^1,2^. These extended trimers represent a high-energy intermediate that ultimately refolds into a compact, hairpin-like post-fusion conformation, drawing the viral and endosomal membranes into close apposition and driving membrane fusion ^3,4^.

Computational and physiochemical studies of lipid-bilayer fusion suggest multiple kinetic barriers ^5^. A so-called hydration force hinders the approach of two parallel bilayers to separations closer than 10-15 Å ^6^. Distortion of the two bilayers into a hemifusion stalk provides a further barrier ^5^. The hemifusion stalk, in which only the proximal leaflets of the two bilayers have merged, may proceed directly towards nascent fusion pores or towards a longer-lived hemifusion diaphragm ^7^. Formation of a committed, expanding pore from a hemifusion structure appears to be an additional, kinetically rate limiting or otherwise disfavored step ^8^. In recent years, viral membrane fusion across multiple viral families has been extensively characterized using sensitive fluorescence spectroscopy and single-particle microscopy assays ^9–20^. Using conventional fusion assays, DENV was found to utilize bis(monoacylglycero) phosphate, a lipid specific to late endosome, as a cofactor for its endosomal acidification-dependent fusion ^20^. In addition, recent single-particle lipid-mixing studies confirm that flavivirus fusion is a multistep, cooperative process involving multiple E trimers, and can include off-pathway intermediate states that are slowly reversible ^17,21,22^.

Despite the rich mechanistic insight provided by these methodologies, conventional fusion assays inherently report ensemble-averaged behavior over large viral populations, whereas single-particle lipid-mixing assays resolve rare, short-lived intermediates and multiphasic kinetics at the level of individual virions. A unified kinetic description of the intact DENV fusion that links bulk-averaged fusion curves to the stochastic trajectories of single-virion dynamics has yet to be established. For the first time, we have developed a unified kinetic model using the joint analysis of bulk fusion measurements and single-particle lipid-mixing trajectories for dengue virus serotype 2 (DV2), enabling direct mapping of ensemble fusion curves onto the stochastic reaction pathways traversed by individual virions.

Next, monoclonal antibodies (mAbs) exert diverse effects on flavivirus fusion that have been increasingly defined by structural and functional studies ^23,24^. Some neutralizing antibodies inhibit fusion by preventing the conformational rearrangements of the E glycoprotein that are required for membrane merger ^25,26^. For example, the broadly reactive antibody C10 binds across E-protein dimers and stabilizes their quaternary organization, thereby blocking the low-pH–triggered structural transitions necessary for fusion ^25,26^. Cryo-EM structures of zika virus-C10 complexes show stabilization of the prefusion E protein lattice even under acidic conditions that normally promote fusion, consistent with direct inhibition of membrane-proximal fusion steps ^27^. Another broad DENV-reactive antibody SIgN-3C (abbreviated as 3CH5 in this article) neutralizes dengue virus by locking the E protein at the E:E inter-dimer interface on the viral surface, thereby preventing the conformational transitions required for E protein-mediated membrane fusion ^26^.

Together, these observations highlight the complex interplay between antibody binding, E-protein dynamics, and viral membrane fusion. However, how mAbs quantitatively modulate the fine-scale kinetics and mechanistic pathways of flavivirus fusion, including the rates of hemifusion, progression to fusion-pore formation, and stabilization of stalled structural intermediates, as well as their antibody-induced conformational effects, remains obscure. To address this gap, we applied the unified kinetic model of DV2 to investigate the effects of diverse, previously uncharacterized mAbs. This unified model, combined with systematic antibody perturbations, provides a high-resolution mechanistic framework for dissecting how antibodies influence flavivirus entry beyond simple attachment and traditional neutralization readouts. This mechanistic resolution is relevant to the design and evaluation of antibody therapeutics and vaccines against dengue and related flaviviruses.

## MATERIALS AND METHODS

### Lipids

1,2-dioleoyl-sn-glycero-3-phosphocholine (DOPC), 1,2-dioleoyl-sn-glycero-3-phosphoethanolamine (DOPE), L-α-phosphatidylinositol (PI) and bis(monooleoylglycero)phosphate (S,R Isomer) (BMP) were purchased from Sigma Aldrich, Singapore. 1,1’-Dioctadecyl-3,3,3’,3’-Tetramethylindodicarbocyanine, 4-Chlorobenzenesulfonate Salt (DiD) and 1,2-distearoyl-sn-glycero-3-phosphoethanolamine-N-[biotinyl(polyethylene glycol)-2000] (DSPE-PEG-biotin) were purchased from sigma Aldrich. Poly-L-lysine graft PEG polymer (PLL(20)-g[3.5]-PEG(2), abbreviated PLL-g-PEG) and poly-L-lysine graft biotinylated PEG polymer (PLL(20)-g[3.5]-PEG(2)/PEG(3.4)-biotin(50%), abbreviated PLL-g-PEG-biotin) were purchased from SuSoS AG (Dübendorf, Switzerland). Streptavidin protein, Oregon Green-1,2-dihexadecanoyl-sn-glycero-3-phosphoethanolamine (OG-DHPE) were obtained from Thermo Fisher Scientific (Waltham, MA, USA). Polydimethylsiloxane (PDMS) Sylgard 184 elastomer base and curing agent were purchased from Ellsworth Adhesives (Germantown, WI, USA). Chloroform, methanol, and buffer salts were obtained from Sigma-Aldrich.

### DV2 particle and monoclonal antibodies production and purification

Purified DV2 NGC viruses (10^11^ pfu/mL) were kindly provided by our collaborator (P. A. MacAry Lab), produced according to previously published protocols ^28–30^. Recombinant human IgG1 antibodies (3CH5, Ab6, Ab8, Ab10 and Ab17) were produced by transient co-transfection of heavy- and light-chain plasmids into HEK293-6E cells using 293fectin transfection reagent, as described for SIgN-3C ^31^, and the Fc-silenced variant carried the Lala mutations (L234A/L235A) in the heavy chain (Ab17-Lala). Culture supernatants were harvested after [5-7] days, clarified by centrifugation and filtration, and the secreted IgG was captured on Protein A beads, washed with PBS, eluted at low pH (0.1 M glycine, pH 2.7-3.0), and neutralized with (1 M Tris, pH 8.0). Antibodies were exchanged into PBS (pH 7.4), concentrated, and, where needed, filtered by size-exclusion chromatography to remove aggregates. Concentration was determined by absorbance at 280 nm, and purity and integrity were confirmed by SDS-PAGE. Aliquots were stored at -80 °C until use.

### DV2 quantification and neutralization assay

#### Plaque assay and plaque reduction neutralization test (PRNT)

BHK-21 cells were grown to ∼90% confluency in a T75 flask, detached by trypsinization, pelleted by centrifugation, and resuspended in RPMI 1640 supplemented with 10% FBS. A monolayer of cells was seeded in 24-well plates (∼10^5^ cells/mL) and incubated for 24 h at 37 °C and 5% CO_2_. DV2 stock was titrated by 10-fold serial dilution in neat RPMI. The culture medium was removed, and 100 µL of each dilution was added in triplicate to the monolayers. Plates were incubated for 1 h at 37 °C and 5% CO_2_ with tilting every 15 min to prevent drying. The inoculum was then removed, and the cells were overlaid with a warm complete overlay media (1% CMC in RPMI) for 4-5 days. The overlay was removed, and the cells were stained with 0.05% (w/v) crystal violet in 3.5-4% formaldehyde for 3 h and washed under running tap water to reveal plaques as unstained areas. Plaques were counted by visual inspection, and the titer was calculated as PFU/mL = mean number of plaques / (dilution factor × inoculum volume in mL).

#### Plaque Reducing Neutralization Test (PRNT)

Antibodies (3CH5, Ab6, Ab8, Ab10, Ab17 and Ab17-Lala were serially diluted 4-fold in RPMI, from 30 to 0.000458 µg/mL (total of 9 dilutions). Each dilution was mixed with DV2, diluted to give ∼50 PFU per well, and incubated for 1 h at 37 °C. For the negative control, cells were incubated with culture medium alone. For the positive control, DV2 was mixed with diluent alone, with the resulting infectivity defined as 100%. For the isotype control, DV2 was mixed with an isotype-matched irrelevant IgG before incubation with the cells. One hundred microliters of each mixture was added in triplicates to BHK-21 monolayers, and plates were processed as described for the plaque assay (1 h adsorption, CMC overlay, 4-5 days, crystal violet staining, plaque counting). Percent neutralization was calculated as (positive control plaques - antibody dilution plaques)/ positive control plaques) x 100. Dose-response curves were fitted using four-parameter logistic (4PL) regression with a variable slope (GraphPad Prism), and the IC_50_ was defined as the antibody concentration that reduced the plaque count by (50% of the virus control/half of the maximum fitted neutralization). Values are mean ± SD of at least 3 independent experiments, each performed in triplicate.

### Fluorescence labeling of DV2 particles

For ensemble fusion assays viruses were labelled with a quenching concentration of DiD (40 µM). For single-virus fusion assays, viruses were also labeled with DSPE-PEG-biotin at a final concentration of 1 µM, in addition to DiD. DiD was dissolved in dimethylsulfoxide (DMSO) to form a stock solution. The concentration of the DiD stock solution was determined using its molar extinction coefficient of 260000 M^-1^cm^-1^. DSPE-PEG-biotin was dissolved directly in 60 µL of labeling buffer (50 mM HEPES, 150 mM NaCl, pH 8). 40 µL of purified viruses were added to the labeling buffer. Finally, DiD was added to a final concentration of 40 µM and DSPE-PEG-biotin was at a final concentration of 1 µM. After incubation for 1.5 hours at room temperature, viruses were filtered using MicroSpinTM S-200 size exclusion HR columns (GE Healthcare, Singapore) to remove free dye. Labeled viruses were stored in basic buffer conditions at -80°C until used. The approximate concentration of labeled viruses was determined by “splat” assay.

### “Splat” assay to determine DV2 concentration

The approximate concentration of labeled DV2 particles was determined using a “splat” assay ^32^. DiD and DSPE-PEG-biotin labeled DV2 particles were mixed at a 1:1 ratio with 100-nm Rh-PE and Biotin PE-labeled 100 nm liposomes. The mixture was then introduced into a freshly prepared microfluidic flow cell coated with biotinylated poly-L-lysine-polyethylene glycol (PLL-PEG-biotin). After saturating the flow cell with streptavidin, the DV2-LEM mix was incubated for several minutes at room temperature. Under these conditions, both DV2 particles and liposomes rapidly adsorb (“splat”) onto the glass coverslip. Unbound particles were removed by washing with basic buffer. The assay was performed using DS Fluorescence images of DV2 particles and liposomes were acquired in separate fluorescence channels from at least 10 different regions of interest (ROIs). The number of particles in each image was quantified using custom Matlab scripts. Images from the two fluorescence channels were independently segmented using adaptive local thresholding, followed by connected-component labelling. To minimize the contribution of spectral crosstalk, particles detected in the DV2 channel that overlapped with LEM channel were excluded from the DV2 particle count. The nominal concentration of the 100 nm liposomes was estimated using a back-of-the-envelope calculation based on their size and lipid concentration 32. The approximate concentration of DV2 particles was then estimated from the ratio of the number of DV2 particles to liposomes observed per field of view, assuming quantitative adsorption of both species to the glass coverslip. Using this approach, the stock concentration of DiD-labeled DV2 particles was estimated to be ∼100 pM, after accounting for the dilutions introduced during sample preparation.

### Late endosomal membrane (LEM) composition liposome preparation

Liposomes were prepared using the thin-film hydration method followed by membrane extrusion, as described ^33^. The lipid composition was selected to mimic the late endosomal membrane and consisted of 1,2-dioleoyl-sn-glycero-3-phosphocholine (DOPC), 1,2-dioleoyl-sn-glycero-3-phosphoethanolamine (DOPE), phosphatidylinositol (PI), and bis(monoacylglycero)phosphate (BMP) at a molar ratio of 5:2:1:2, corresponding to 50, 20, 10, and 20 mol%, respectively. The required lipids were mixed in the desired molar ratios in chloroform in a clean glass vial. The organic solvent was evaporated, and the resulting lipid film was dried under vacuum at approximately 150 mbar for 4 h to remove residual chloroform. The dried lipid film was hydrated overnight with hydration buffer containing 50 mM HEPES, 150 mM NaCl, and 1 mM MgCl_₂_ (pH 8). The hydrated suspension was vortexed for 30 s to facilitate lipid dispersion and subsequently incubated at 4 °C overnight. The resulting multilamellar vesicle suspension was then subjected to polycarbonate membrane extrusion with a pore diameter of 100 nm. The resulting liposome suspension was collected into a clean glass vial and maintained on ice until use. In case of SRB-filled LEM liposomes, 30 mM SRB dye was added to the hydration buffer. For two-step single virus assay that contains both hemifusion and pore formation step of DV2 virus, in addition to SRB-loading, LEM liposomes were hydrated with 0.1 mol % of biotin-PE to attach liposomes with streaptavin.

### Fluorescence spectroscopy and DV2 ensemble fusion assay

Fluorescence spectroscopy measurements were done on a Cary Eclipse Fluorescence Spectrophotometer (Agilent) with a temperature control module, using Hellma® fluorescence cuvettes with an internal chamber volume of 50 µL. Excitation and emission wavelengths of 532 nm and 585 nm were used to track the intensity of SRB in real-time while for DiD monitoring excitation and emission wavelengths of 638 nm and 670 nm were used. Both hemifusion and pore formation reaction were performed in pseudo first order conditions with the concentration of SRB-filled LEM liposomes being at least 1000-fold more than the DV2 concentration. All fusion reactions were performed in either basic buffer conditions of 50 mM HEPES, 150 mM NaCl, pH 8 or acidic buffer conditions of 50 mM Citric acid, 150 mM NaCl, pH 5.3 at 20°C. All curve fitting was done using OriginProTM software (ver 9.5 5).

### Flow-Cell Fabrication

Glass microscope cover slips (25 × 25 mm, No. 1.5; VWR Scientific) were cleaned and functionalized with (3-glycidooxypropyl)tri methoxysilane followed by overnight incubation with a mixture of PEG-biotin (polyethylene glycol functionalized with biotin) and non-functionalized PEG (at a 10% ratio) to passivate glass microscope slides. Flow-cell channels were constructed by sandwiching 250-μm-thick double-stick tape (Grace Bio-Labs), with a 15 × 3-mm channel cut out, between the PEG-Biotin-functionalized coverslip and PDMS with holes drilled at either end of the channel. Polyethylene tubing was inserted into the holes to allow exchange of buffer solutions.

### Total-internal reflection fluorescence (TIRF) microscopy

For imaging, we employed a modified version of the alternating-laser excitation (ALEX) approach ^34,35^. Instead of using a high-speed digital signal generator to synchronize illumination and detection, we opted to use the camera’s TTL FIRE output to trigger either the first or the second laser at a pre-defined on-time when a new frame is exposed. The TIRF microscope setup featured an objective-based TIRF microscope equipped with 100× oil immersion (PlanApo; 100×, NA 1.45; Olympus) objective. Our setup included laser lines 532 nm LS 150 mW (OBIS Coherent, CA) and 638 nm LuxX 200 mW (Omicron, Germany) with modulation capabilities of up to 150 kHz, both combined into a single fiber output using a laser engine (Omicron LightHUB+, Germany). Divergent excitation lights were coupled through a two-lens TIRF illuminator module IX2-RFAEVA-2 (Olympus, Japan) before passing through a dichroic (Di01-R405/488/532/638, Semrock, USA) focusing light to the back focal plane of the TIRF objective. The fluorescence emission passes through the same dichroic mirror for the dual-channel measurements. It is further separated with an image splitter device to split spatially equivalent emission signals into two halves of a camera chip (OptoSplit II, Cairn Research, UK). The image splitter was fitted with 640 nm dichroic, 680/42 (Semrock, USA), and ET575/50m (Chroma Technology Corp, USA) emission filters. We used a back-illuminated EMCCD camera (iXON 860; 128 × 128 pixels; Andor, UK) for the detection. Finally, the image stack was collected with a home-built data acquisition software running directly through Fiji built using Andor Software Development Kit (SDK) (version: 2.103.30031.0).

### Single-DV2 hemifusion assay

Initially PLL-PEG-Biotin coated flow cells were filled with streptavidin and later 20 μL of DV2 particles labelled with DSPG-PEG-biotin, a biotin-functionalized PEG-lipid, to enable their subsequent immobilization through biotin–streptavidin interactions (typical concentration ∼50 pM) were added to the flow cell and incubated for 10 min at RT to facilitate binding with streptavidin. Unbound VLPs were removed by rinsing with 1 mL basic buffer by syringe pump, flow rate 500 μL/min. Proper binding was verified by fluorescence microscopy imaging in the DiD channel, and a suitable location was chosen. A hemi-fusion video micrograph was then initiated by introducing 100 nm LEM liposomes (∼800 pM) in acidic conditions. The volume of cell was calculated to be ∼20 µL and thus within the first few seconds of the video, the pH was lowered by buffer exchange into the flow cell, and individual DV2s were then monitored for 5 min. Calibration measurements observing the decrease in fluorescence intensity of pH-sensitive Oregon Green-DHPE in supported docked liposomes demonstrated that the uncertainty in the timing of pH drop using this approach was ∼1-2 s, much shorter than the average timescale of hemi-fusion (tens of seconds).

### Single-DV2 hemifusion and pore formation assay

After incubating DiD-DV2 as mentioned in above single virus hemifusion assay, another layer of streptavidin was deposited on viruses to interact with DSPG-PEG-biotin. After removing free streaptavidin from PDMS channel, the SRB-loaded LEM liposomes with biotin-PE on surface were introduced into the chamber and allowed to interact with the streptavidin containing immobilized viruses. Liposome docking was monitored by detecting individual liposomes at virus-associated positions. By flowing acidic buffer, lipid mixing and hemifusion were assessed by monitoring dequenching of the self-quenching membrane dye DiD as it redistributed from the liposomal membrane into the viral membrane. Subsequent fusion-pore formation and content mixing were assessed using liposomes containing self-quenching SRB, with dye dequenching providing a readout of content dilution following pore formation. Individual DV2-LEM interactions were monitored over time by TIRF microscopy, enabling the characterization of docking, hemifusion, and pore-formation kinetics at the single-particle level.

### Data analysis

Fluorescence image sequences were analyzed using a custom Python pipeline. Background fluorescence was estimated using a rolling-ball algorithm and subtracted from the images. Fluorescent spots were identified as local intensity maxima above the surrounding background in a time-averaged reference image. For each spot, fluorescence intensity traces were extracted from individual pixels within a circular ROI (radius: 3 pixels), and the pixel exhibiting the strongest positive intensity transition was selected for further analysis.

Fusion events were detected using two complementary methods based on the derivative and intensity level shifts of the fluorescence traces. Rapid intensity increases were identified from significant positive peaks in the derivative of smoothed intensity traces, while slower or smaller transitions were detected by comparing fluorescence intensity levels before and after potential events. Candidate events were combined and validated based on the magnitude and signal-to-noise ratio of the intensity increase to minimize false-positive detections.

For single-channel (hemifusion assay) analysis, positive fluorescence transitions were identified as hemifusion events. For dual-channel (hemifusion and pore formation assay) analysis, hemifusion events were detected on the DiD-DV2 channel using the same procedure. The corresponding LEM channel signals were analyzed within a small region around each left-channel spot, allowing for minor spatial offsets without independent spot detection. Events detected in the two channels were compared to identify two-step fusion events. The time delay between hemifusion and fusion pore formation was calculated as Δt=(n_pore-n_hemi) Δt_frame, where n represents the corresponding frame indices. The complete analysis code and parameter settings are available at [https://github.com/Biophysical-Fluorescence-Laboratory/Dengue_Fusion_Analysis].

## Results and Discussion

### DV2 fusion proceeds through two parallel kinetic pathways, with reversible off-pathway intermediates

We monitored hemifusion and pore-formation kinetics of DiD-labelled DV2 to the SRB-filled LEM liposomes in ensemble conditions by tracking the increase in DiD and SRB fluorescence, respectively (Figure 1A). To monitor the two fusion kinetics simultaneously, the DV2 particles were labelled with the lipophilic dye, DiD, at a self-quenching concentration, while the LEM liposome were filled with the water-soluble dye, SRB, also at a quenching concentration. In acidic pH, when the DV2/LEM complex is formed, the complex can proceed to hemifusion followed by pore-formation. In hemifusion, lipids mix and DiD is diluted by laterally traversing into the larger LEM liposome membrane, which unquenches its fluorescence while SRB remains trapped inside the liposome (Figure 1A). Subsequently, in pore-formation, SRB is released and diluted due to opening of a fusion pore which leads to increase in its fluorescence (Figure 1A). We observe continuous increase in fluorescence intensity of both DiD (Figure 1A green trace in panel I) and SRB (Figure 1A red trace in panel II) only at acidic pH (5.3) before reaching a plateau. No increase in either DiD or SRB fluorescence was observed at pH 8 (Figure 1A grey traces in panel I and II), demonstrating that the DV2 fusion with LEM liposomes is acid-triggered. The real-time fluorescence intensity traces of the DV2/LEM hemifusion kinetics as well as the DV2/LEM pore-formation kinetics were fitted to a biexponential equation [1], where *I(t)* is the actual fluorescence intensity either at 585 nm, upon excitation at 532 nm for DV2/LEM hemifusion kinetics or at 670 nm, upon excitation at 640 nm for DV2/LEM pore-formation kinetics. *I_0_* and *I_f_* are fluorescence intensities at the start and at the end of the fusion reaction, respectively. *k_obs1_* and *k_obs2_* are the pseudo first order fast and slow reaction rates, *a* is the relative amplitude of the fast component and *t_0_* is the start time of the reaction.

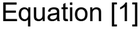

Fitting the real-time traces of both DV2/LEM hemifusion and DV2/LEM pore-formation kinetics yielded rate constants for the fast and slow phases (*k_obs1_* and *k_obs2_*) that differed by at least one order of magnitude (Table 1), indicating a reaction mechanism with two parallel pathways ^36–40^ (Scheme 1).

**Scheme 1.**
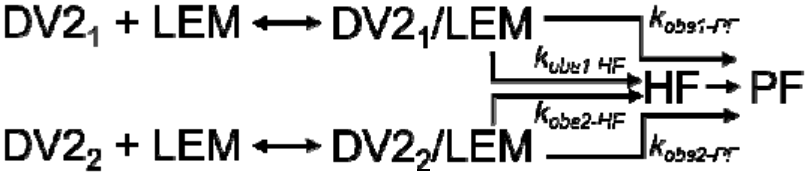

Here, DV2_1_ and DV2_2_ are two subpopulations of DV2, while DV2_1_/LEM and DV2_2_/LEM represent the corresponding complexes formed in the presence of LEM liposomes. HF and PF denote the hemifused and pore-formed states, respectively. k_obs1-HF_ and k_obs1-PF_ represent the fast rate constants for hemifusion and pore formation, respectively, while k_obs2-HF_ and k_obs2-PF_ represent the slow rate constants.

Both the fast and slow fusion pathways likely arise from distinct DV2/LEM complexes (DV2_1_/LEM and DV2_2_/LEM), which in turn may originate from at least two morphologically distinct populations of DV2 (DV2_1_ and DV2_2_), although additional morphologies cannot be excluded ^23,24,29^ (Scheme 1). The slow rate constant for pore formation (*k_obs2-PF_*) was approximately two-fold lower than that for hemifusion (*k_obs2-HF_*) (Table 1) and is consistent with hemifusion preceding pore formation. To examine how pH affects the hemifusion and pore-formation pathways, we performed both reactions at pH 5.0, 5.3, 5.7, and 6.0 (Figures 1A panel III and IV). Consistent with previous studies ^10,11,17^, the extent of DV2 hemifusion (Figure 1A Panel III) and the rate constant of the fast phase (*k_obs1-HF_*; Table 1) both decreased gradually (∼22%) with increasing pH, indicating that the pH dependence of DV2 hemifusion is mainly governed by the fast kinetic pathway. In contrast, for DV2 pore formation, only the rate constant of the slow phase (*k_obs2-PF_*) decreased gradually (∼25%) with increasing pH, suggesting that pH primarily modulates the kinetics of the slow pathway rather than the fraction of particles proceeding through the fast pathway. Together, these results suggest that, under the conditions tested, hemifusion and pore formation are differentially sensitive to pH, with hemifusion regulated mainly through the fast pathway and pore formation through the slow pathway.

**Figure 1:**
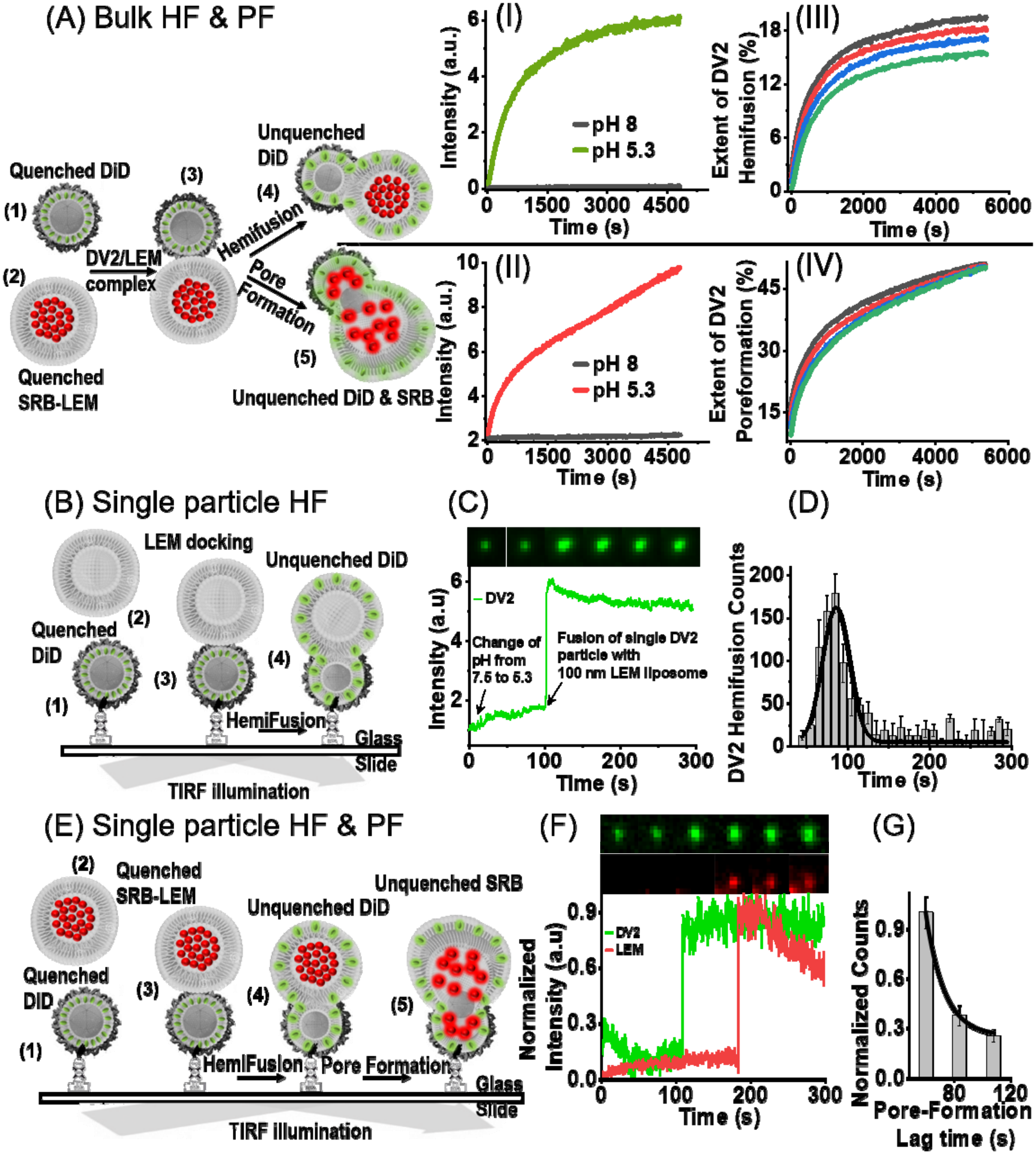
DV2 fusion with LEM liposomes in bulk solution and at single particle level. **(A) Schematic representing DV2 hemifusion and pore formation in ensemble conditions:** DV2 (step 1) and LEM liposomes (step 2) are labeled with DiD and SRB at self-quenching concentrations, respectively. DV2 and LEM dock to form a DV2/LEM complex (step 3), which can proceed by two pathways. In hemifusion, lipid mixing dilutes DiD and unquenches its fluorescence (step 4). In pore formation, a fusion pore releases SRB, increasing its fluorescence (step 5). (I) Real-time DiD dequenching (hemifusion; ex/em 532/585 nm) of 0.6 pM DV2 with 750 pM LEM (∼1250-fold excess) at pH 5.3 (green) and pH 8 (black). (II) Real-time SRB dequenching (pore formation; ex/em 638/670 nm) under the same conditions at pH 5.3 (red) and pH 8 (black). (III, IV) Extent of hemifusion (III) and pore formation (IV) after acidification to pH 5.0 (black), 5.3 (red), 5.7 (blue), and 6.0 (green) at 25 °C, expressed as a percentage of the maximum signal after addition of 0.1% Tween 20. Traces were fitted with Equation 1; parameters are in Table 1. **(B) Schematic representation of the single particle hemifusion assay.** DiD-labeled DV2 are immobilized on a glass slide through Streptavidin-biotin interactions in microfluidic flow cell (step 1). Under acidic conditions, LEM liposomes introduced (step 2) to dock onto DV2 (step 3), and hemifusion (step 4) is detected as an increase in DiD fluorescence under TIRF illumination. **(C) Example of DV2 hemifusion:** The intensity of single DV2 stays low at about 1 to 1.8 a.u. (green trace) after the pH is changed from 7.5 to 5.3 at ∼20 seconds and increases sharply to about 6 a.u. at ∼100 seconds. **(D)** Distribution of hemifusion waiting times of individual DV2 particles at 25 °C (n = 1008 events from total 5600 docked particles; error bars are the SD calculated from at least 3 independent experiments). The black line is a gaussian fit (mean hemifusion time, 86 ± 3 s). **(E) Schematic representation of the single particle hemifusion and pore formation assay.** After docking (step 3), hemifusion unquenches DiD (green) (step 4), and the subsequent opening of a fusion pore releases SRB (red) (step 5). **(F) The two-color hemifusion and pore formation:** The fluorescence intensity of the DV2 (green) channel rises sharply at ∼110 seconds to ∼0.85 a.u while the fluorescence of LEM (red) channel stays low until ∼180 seconds, then rises suddenly. The roughly ∼70-80 s delay between the two events is the lag between hemifusion and pore formation. **(G)** The histogram shows the distribution of pore formation lag times, with an exponential decay fit (black line) with value of 0.2 (± 0.03) s^-1^.

**Table 1.** kinetic parameter obtained for DV2/LEM hemifusion and pore formation kinetics in ensemble conditions.

|  | **Hemi-Fusion kinetics** |  |  |  | **Pore-Formation kinetics** |  |  |  |
|---|---|---|---|---|---|---|---|---|
| **Sample** | **a (%)** | **k<sub>obs1-HF</sub> (x10<sup>4</sup>)** | **k<sub>obs2-HF</sub> (x10<sup>4</sup>)** | **I<sub>f</sub>/I<sub>0</sub>** | **a (%)** | **k<sub>obs1-PF</sub> (x10<sup>4</sup>)** | **k<sub>obs2-PF</sub> (x10<sup>4</sup>)** | **I<sub>f</sub>/I<sub>0</sub>** |
| **DV2** | 38 ± 4 | 52 ± 2 | 7.1 ± 0.4 | 18 ± 4 | 24 ± 2 | 61 ± 4 | 3.2 ± 0.1 | 4.2 ± 1.2 |
| **DV2 (pH 5)** | 39 ± 3 | 55 ± 2 | 7.4 ± 0.4 | 22 ± 3 | 28 ± 1 | 56 ± 2 | 3.3 ± 0.2 | 4.5 ± 0.3 |
| **DV2 (pH 5.3)** | 40 ± 2 | 51 ± 2 | 7.5 ± 0.5 | 18 ± 2 | 24 ± 3 | 55 ± 3 | 2.8 ± 0.2 | 4.4 ± 0.4 |
| **DV2 (pH 5.7)** | 29 ± 4 | 46 ± 3 | 8 ± 0.3 | 15 ± 4 | 20 ± 2 | 55 ± 2 | 2.6 ± 0.1 | 4.3 ± 0.5 |
| **DV2 (pH 6)** | 34 ± 3 | 43 ± 3 | 8.3 ± 0.4 | 13 ± 2 | 18 ± 1 | 54 ± 2 | 2.4 ± 0.2 | 4.4 ± 0.5 |
| **DV2+3CH5** | 23 ± 3 | 24 ± 4 | 3 ± 0.6 | 6 ± 1 | 20 ± 1.5 | 21.1 ± 3 | 2.5 ± 0.6 | 3 ± 0.4 |
| **DV2+Ab6** | 26 ± 2.5 | 28 ± 3 | 3.4 ± 0.1 | 15 ± 3 | 7 ± 2 | 15 ± 2.3 | 3.2 ± 0.3 | 2.5 ± 0.7 |
| **DV2+Ab8** | 24 ± 3 | 21 ± 6 | 4 ± 0.4 | 11 ± 2 | 12 ± 3 | 34 ± 1.6 | 2.8 ± 0.7 | 2.2 ± 0.6 |
| **DV2+Ab10** | 39 ± 3.5 | 42 ± 7 | 6.2 ± 0.2 | 10 ± 2 | 20 ± 5 | 59 ± 2 | 2.7 ± 0.1 | 3 ± 0.4 |
| **DV2+Ab17** |  |  | 3.2 ± 0.4 | 6 ± 1 |  |  | 3.2 ± 0.6 | 2.5 ± 0.3 |
| **DV2+Ab17-Lala** |  |  | 2.2 ± 0.3 | 11 ± 2 |  |  | 3.6 ± 0.2 | 2.5 ± 0.4 |

Studies of flavivirus fusion ^10,11,17^, including those using dengue virus like particles (VLPs) ^21^, have identified an off-pathway state in which flavivirus particles are arrested before productive fusion ^17,21,22^. To test whether infectious DV2 also contains an off-pathway state, we fitted the hemifusion ( Figure S1A) and pore-formation ( Figure S1B) kinetics with a four-state “per-particle” kinetic model ^21^, adapted from the off-pathway fusion mechanism previously described for West Nile virus, Zika virus, and dengue virus-like particles (VLPs) (^17,21,22^; see Supplementary Information related to Figure S1). In this model, a fraction of docked particles is diverted into a non-productive (off-pathway) state and does not proceed to fusion (insets of Figure S1). We compared the fits with those of a linear model that has no off-pathway branch (Scheme 1 and 2 in Supplementary information). The off-pathway models gave 2.3-fold (hemifusion) and 3.6-fold (pore formation) lower residual sum of squares and were strongly preferred by the Akaike Information Criterion (ΔAIC = 798 and 1,205, respectively; Akaike weight of the linear model <10^-100^ or (<1 in 1 × 10^100^); Figure S1 supplementary, Table S1). These results indicate that, as reported for VLPs and other flaviviruses, infectious DV2 also undergoes an off-pathway fusion mechanism, in which a subpopulation of particles is diverted from the productive fusion.

Interestingly, the off-pathway state and the two parallel pathways are not mutually exclusive. The one order of magnitude difference in biexponential kinetics (Table 1) indicate kinetic heterogeneity among productive DV2/LEM complexes, which may reflect structural heterogeneity among DV2 particles, including partially mature and mosaic virions and temperature-dependent smooth and bumpy forms ^29,41–43^, as well as differences in envelope-protein dynamics ^23^. In contrast, the off-pathway branch accounts for docked particles that do not complete fusion ^17,21,22^, and thus for the incomplete extent of hemifusion. Together, the fast and slow pathways determine how fast productive particles fuse, whereas the off-pathway state determines the fraction that undergoes fusion. Consistent with the pH dependence of flavivirus fusion ^10,11,17^, the ∼22% decrease in hemifusion extent with increasing pH (Figure 1A Panel III) may reflect greater partitioning into the off-pathway state, while the decreases in *k_obs1-HF_* and *k_obs2-PF_* reflect slower progression through the fast and slow pathways, respectively.

### Multiple pre-hemifusion and hemifusion states precede a single rate-limiting pore-formation state in DV2 fusion

To further dissect the DV2 fusion mechanism, we investigated the hemifusion kinetics of individual DV2 particles using a single-particle lipid-mixing assay (Figure 1B), adapted from assays previously used to study other enveloped viruses ^9,17,44–46^ and dengue VLPs ^21^. Briefly, DV2 particles labeled with DiD at a self-quenching concentration were immobilized through streptavidin-biotin interactions on a glass coverslip coated with biotinylated polyethylene glycol (PEG-biotin) inside a polydimethylsiloxane (PDMS) microfluidic flow cell. LEM liposomes were then introduced into the flow cell at acidic pH (5.3), which triggered their docking to the immobilized DiD-labeled DV2 particles and subsequent hemifusion (Figures 1B and 1C). Like ensemble measurements, hemifusion was detected by fluorescence video microscopy as dequenching of DiD resulting from lipid mixing between the LEM liposome and the immobilized DV2 particle (Figure 1C). Because each DV2 hemifusion event is recorded individually, in addition to the fraction of particles that undergo hemifusion, this approach also yields the distribution of waiting times before dequenching (Figure 1D). Therefore, single-particle lipid-mixing assay can resolve kinetic heterogeneity that is averaged out in bulk measurements ^17^.

The distribution of waiting times between acidification and DiD dequenching for individual DV2 particles (n = 1008 hemifusion events, pooled from experiments at 25 °C and pH 5.3) showed a mean hemifusion waiting time of ∼85 s (Figure 1D and Table 2). The cumulative distribution function (CDF) of these waiting times plateaued at ∼18% of docked particles (Figure 2A, Figure 3A black trace (showing total number of observed particles as 5600) and Table 1), indicating that only a fraction of DV2 particles undergoes hemifusion under these conditions. This extent is comparable to that measured in the ensemble assay (compare Figure 2A with Figure 1A Panel III). The remaining ∼82% of docked particles did not hemifuse within the observation time of 300 s, as expected for a population containing an off-pathway or non-fusogenic fraction ^17,21^. A single sigmoidal function failed to describe the CDF, underestimated the rapid rise at 60-110 s and overestimated the data at 150-210 s (R² = 0.9748), whereas a two-component function captured both the fast and slow kinetic phases (R² = 0.9991) (Figure 2A), in agreement with the fast and slow kinetic phases observed in the ensemble measurements (Table 1). We therefore fit the CDF with a double-sigmoidal function (equation 2), which resolved two populations of DV2/LEM complexes that differ in their hemifusion waiting times and corresponding transition rates (Figure 2B and Table 2):

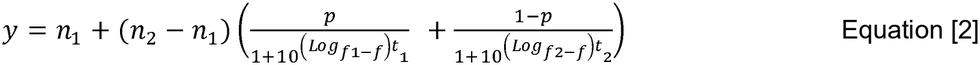

where, *n_1_* and *n_2_* are the Initial and final fraction of hemifused viruses, respectively. *f_1_* and *f_2_* are half-maximal effective hemifusion time of complex 1 and complex 2, respectively. *t_1_* and *t_2_* are the rate of transition for complex 1 and 2. *P* is the proportion corresponding to complex 1 fusion time and *f* is the variable hemifusion time of DV2/LEM complex.

**Figure 2:**
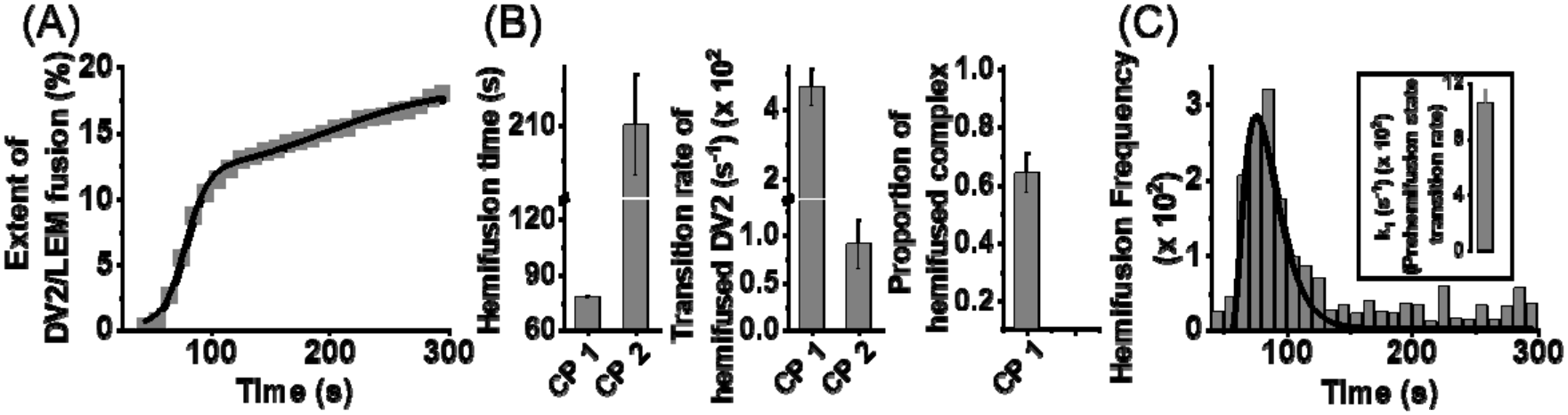
Single-particle analysis of DV2/LEM hemifusion and multi-step pre-hemifusion states. **(A)** Cumulative (CDF) extent of DV2/LEM hemifusion (percentage of docked DV2 particles) as a function of time after acidification (grey squares). The black line represents the fit with equation 2 and the obtained values are provided in table 2. **(B)** Parameters obtained from the double-sigmoidal fit (equation 2) from panel B for the two DV2/LEM complexes: characteristic hemifusion time (left; complex 1 (CP 1), ∼78 ± 1 s; complex 2 (CP 2), ∼209 ± 21 s), transition rate into the hemifused state (complex 1 (t_1_), 4.6 ± 0.5 ×10^-2^ s^-1^; complex 2 (t_2_), 0.9 ± 0.2 × ×10^-2^ s^-1^), and proportion of hemifusing particles in complex 1 (right; 64 ± 6%). Y axes are broken to show both values. Obtained values are provided in table 2. **(C)** Frequency distribution of the hemifusion waiting times fitted with a gamma distribution (black line; Equation 3). Inset: fitted pre-hemifusion transition rate k_1_ = 0.105 ± 0.01 s^-1^. Obtained values are provided in table 2. Error bars are the SD calculated from at least 3 independent experiments.

**Figure 3:**
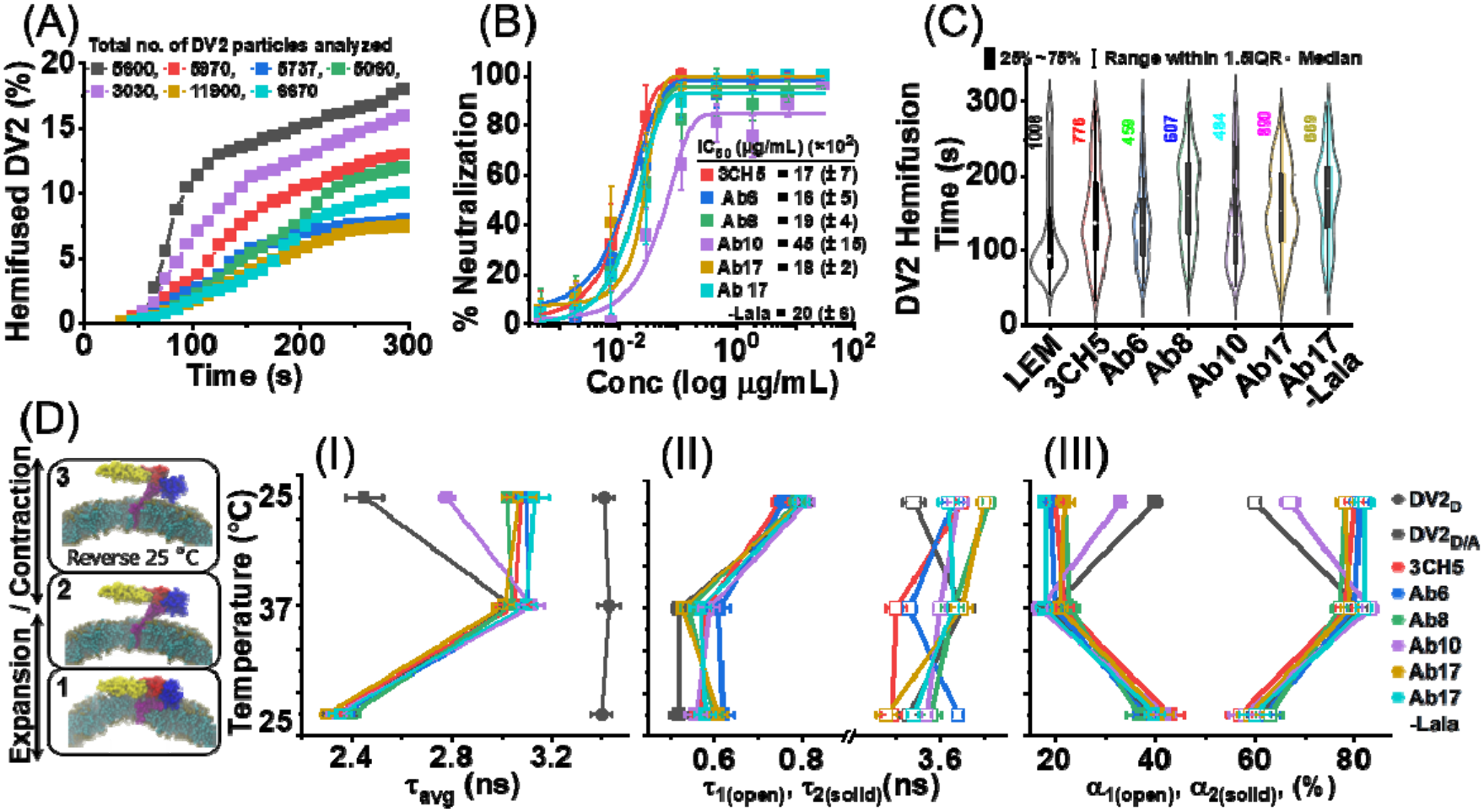
Antibodies reduce the fraction of DV2 particles that undergo hemifusion. **(A)** CDF of DV2 particles that underwent hemifusion as a function of time after acidification (pH 5.3, 25 °C) in absence (black) and in the presence of 500 nM concentration of 3CH5 (red), Ab6 (blue), Ab8 (green), Ab10 (purple), Ab17 (yellow), or Ab17-Lala (cyan). The total number of DV2 particles analyzed for each condition (n = 5600, 5970, 5737, 5060, 3030, 11900, and 6670, in the order DV2, 3CH5, Ab6, Ab8, Ab10, Ab17, and Ab17-Lala). CDFs were fitted using equation 2 and the parameters are provided in Table 2. **(B)** Neutralization of DV2 by 3CH5, Ab6, Ab8, Ab10, Ab17, and Ab17-Lala, as percent neutralization versus antibody concentration (log scale; mean ± SD, at least 3 independent experiments). Lines are sigmoidal dose-response fits, and the IC_50_ values (mean ± SD) are provided. **(C)** Distribution of single-particle hemifusion times for DV2 (n = 1008 events) and for DV2 with 3CH5 (n = 776), Ab6 (n = 459), Ab8 (n = 607), Ab10 (n = 484), Ab17 (n = 890), and Ab17-Lala (n = 669), recorded for 300 s at pH 5.3 and 25 °C. Violin outlines show the kernel density estimate (boxes, 25^th^-75th percentiles; whiskers, range within 1.5 × the interquartile range; open circles, medians). **(D) Conformational changes in envelope protein.** (I) The tr-FRET lifetime data for single- and dual-labeled 5 × 10^7^ pfu/ml DV2 fitted to a mono- and biexponential decay model, respectively. Average fluorescence lifetimes (τ_avg_) of donor-only-labeled (grey solid circles) and dual-labeled (grey solid squares) 5 × 10^7^ PFU/mL DV2 were collected during temperature increase from 25°C to 37°C followed by decrease from 37°C to 25°C. The average lifetime value of ∼3.1 ns for DV2 corresponds to unquenched or expanded form (inset 2), whereas the two other lifetimes in the range of ∼2.4 ns represents virus particles that were unexpanded (inset 1) or undergo contraction (τ_avg_ < 3.0 ns) (inset 3). **(II)** Lifetime amplitudes correspond to populations with low-FRET (open squares; dashed lines) and high-FRET (filled squares; solid lines). **(III)** Discrete lifetimes: The value of ∼3.6 ns for DV2 corresponds to unquenched or expanded form (inset 2), whereas the second lifetime of ∼0.6 ns represents virus particles that were unexpanded (inset 1) or undergo contraction (inset 3). Obtained values are provided in Table S2.

**Table 2.** kinetic parameters obtained by single particle analysis of DV2/LEM hemifusion and multi-step pre-hemifusion processes.

| **Sample** | **Gaussian Eq. fitted HF time (s)** | **Complex 1** |  |  | **Complex 2** |  | **Pre-HF state transition rate, k<sub>1</sub> (s<sup>-1</sup>) (x 10<sup>2</sup>)** |
|  |  | **HF Time (s)** | **Transition rate, t<sub>1</sub> (s<sup>-1</sup>) (×10<sup>3</sup>)** | **Fraction (%)** | **HF Time (s)** | **Transition rate, t<sub>1</sub> (s<sup>-1</sup>) (×10<sup>3</sup>)** |  |
|---|---|---|---|---|---|---|---|
| **DV2** | 86 ± 3 | 78 ± 1 | 46 ± 5 | 64 ± 6 | 209 ± 21 | 9 ± 2 | 10.5 ± 1 |
| **DV2+3CH5** | 133 ± 5 | 115 ± 4 | 16 ± 1 | 73 ± 8 | 215 ± 19 | 12.1 ± 3 | 2.8 ± 0.7 |
| **DV2+Ab6** | 116 ± 4 | 114 ± 8 | 17 ± 3 | 79 ± 9 | 218 ± 21 | 11.6 ± 2 | 2.2 ± 0.4 |
| **DV2+Ab8** | 172 ± 6 | 113 ± 3 | 20 ± 1 | 65 ± 3 | 208 ± 20 | 9 ± 1 | 2.3 ± 0.3 |
| **DV2+Ab10** | 85 ± 10 | 87 ± 3 | 38 ± 5 | 56 ± 8 | 213 ± 24 | 9 ± 2 | 5.7 ± 0.8 |
| **DV2+Ab17** | 152 ± 5 | 120 ± 13 | 24 ± 4 | 22 ± 4 | 217 ± 21 | 11 ± 9 | 1.7 ± 0.6 |
| **DV2+Ab17-Lala** | 188 ± 8 | 114 ± 4 | 23 ± 7 | 19 ± 3 | 207 ± 22 | 10 ± 1 | 2.7 ± 0.5 |

Complex 1, with a characteristic waiting time of ∼80 s, accounted for 64% of the hemifusing particles, whereas complex 2, with a characteristic waiting time of ∼210 s, accounted for the remaining 36% (Figure 2C and Table 2). Hemifusion is therefore dominated by the fast-fusing complex, although a substantial fraction of particles proceeds through the slow complex. The transition rate (t_1_) of complex 1 into the hemifused state was ∼5-fold higher than that of complex 2 (t_2_) (Table 2). Together, these results indicate that hemifusion proceeds through at least two kinetically distinct DV2/LEM complexes, consistent with the fast and slow pathways inferred from the ensemble measurements, and that both operate in parallel with a non-fusing fraction of particles.

The waiting-time distribution of DV2 hemifusion events shows a rise followed by a decay (Figure 1D). A single rate-limiting step would give a monotonically decreasing, exponential distribution, so this shape indicates that hemifusion requires more than one kinetic step and therefore involves one or more intermediate states ^13^. We therefore described hemifusion with a minimal sequential model of N sequential transitions of equal rate constant k_1_ between the initial state and the hemifused state (Scheme 2):

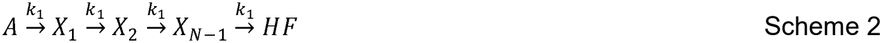

Where A is the initial configuration at t = 0, the time of the pH drop, and HF is the hemifused state at time t. The same scheme also represents N independent events, with the requirement that all N must take place (parallel or sequentially) to induce hemifusion. The waiting time probability density for this scheme is a gamma distribution ^13,47^:

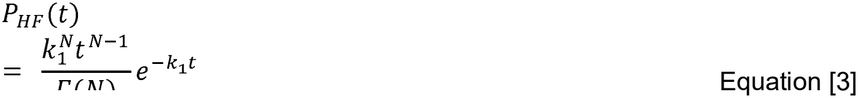

Fitting Equation 3 to the hemifusion frequency distribution (Figure 2C) gave k_1_ = 0.105 ± 0.01 s^-1^ and N = 3.1 ± 0.2. We also fitted the data with k_1_ as the only free parameter and N fixed at 2, 3, 4, 6, 8 or 10 (Figure S2A). The χ² goodness of fit as a function of N (Figure S2B) showed a minimum at N = 3, indicating that approximately three sequential steps, or three independent events, precede and limit hemifusion under these conditions. A plausible molecular correlate is the requirement for several E-protein trimers: in West Nile virus, hemifusion requires at least two adjacent trimers, and trimer formation with membrane engagement of the fusion loops is rate-limiting ^11^. Since flaviviruses are also structurally heterogeneous and conformationally dynamic ^23,24,29,41–43^, we propose that these steps correspond to three morphologically distinct pre-hemifusion states of DV2 (DV_1_, DV_2_ and DV_3_) that interconvert sequentially after acidification (DV_1_ → DV_3_ → DV_2_), with k_1_ being the effective rate constant of each interconversion (Figure S2C, M1 Model). Assuming an identical k_1_ for all interconversions is likely a simplification; however, unequal rate constants would not be expected to alter our conclusions substantially. Hemifusion is a downstream state accessible only from fusion-competent pre-hemifusion intermediates. Two of the three pre-hemifusion states are competent, and we assign them to the two DV2/LEM complexes resolved in the single-particle CDF (complexes 1 and 2; Table 2), which are consistent with the fast and slow pathways inferred from the ensemble kinetics (Table 1). The 64:36 distribution of fusing particles between the two complexes reflects the fraction of particles that completes the hemifusion from each state with transition rate, t_1_. The third pre-hemifusion state (DV_3_) is probably not competent to initiate hemifusion, and particles that remain in it, or that are diverted from the sequence, would account for the non-fusing (off-pathway) fraction ^17,21,22^ (Figure S2C, M1 Model). Our model can therefore explain the number of steps (N ≈ 3), the two parallel pathways, and the incomplete extent of hemifusion by a single mechanism in which the distribution of DV2 particles among pre-hemifusion states determines which route a particle takes to hemifusion and whether it completes it (Figure S2C, M1 Model):

Next, to determine whether pore formation follows hemifusion as a separate step, we imaged DiD (hemifusion) and SRB (content release) simultaneously on individual DV2 particles (Figure 1E and 1F). For this, we used a two-color single-particle fusion assay. In brief, DV2 particles labeled with DiD at a self-quenching concentration were immobilized and LEM liposomes encapsulating SRB at a self-quenching concentration were then introduced and docked onto the immobilized virions, after which fusion was triggered by acidification (pH 5.3) (Figure 1E). Hemifusion and pore-formation were detected by increase in DiD and SRB fluorescence, respectively (Figure 1F). In all analyzed particles, DiD dequenching preceded SRB release, so pore formation was always preceded by hemifusion, and the lag between the two events (Δt = PF(t) - HF(t)) defines the pore formation state. The lag time of pore formation events distribution were found to be fitted with a single exponential (Figure 1G), indicating that pore opening from the hemifused state is governed by a single rate-limiting step with rate constant *PF_obs_* = 0.2 (± 0.03) s^-1^ (Figure 1G), in contrast to the multi-step process proceeding hemifusion. A single rate-limiting step after hemifusion was also found for influenza virus ^13^.

### Monoclonal antibodies primarily perturb pre-hemifusion states by blocking conformational transitions of E protein

To identify which stage of the DV2 fusion mechanism is targeted by neutralizing antibodies, we pre-incubated DV2 with six antibodies (3CH5, Ab6, Ab8, Ab10, Ab17, and the Fc-silenced variant Ab17-Lala) and analyzed hemifusion and pore formation in both ensemble (Figure S3 and Table 1) and single-particle assays (Figures S4, S5 and Table 2). The neutralization potency of these monoclonal antibodies was first assessed using a dose-dependent neutralization assay on BHK21 cells (Figure 3B). All antibodies produced characteristic sigmoidal dose-response curves, with the majority achieving near-complete (>95%) neutralization and comparable half-maximal inhibitory concentrations (IC_50_) in the range of ∼160-200 ng/mL, indicating efficient blockade of viral entry. In contrast, Ab10 plateaued at a lower maximal neutralization (∼85%) and showed notably reduced potency (IC_50_ = 450 ng/mL). The approximately ∼2.5-fold higher concentration of Ab10 required to achieve an effect comparable to that of the other antibodies suggests either reduced epitope occupancy at equivalent concentrations or the presence of a fraction of the viral population that is less susceptible to Ab10-mediated inhibition. Interestingly, the Fc-silenced variant Ab17-Lala retained neutralization potency like wild-type Ab17, indicating that direct virus neutralization is mediated primarily through the antigen-binding (Fab) region and is independent of Fc-effector functions ^48–50^. 3CH5 is SIgn-3C, a human antibody that neutralizes all four dengue serotypes and recognizes a quaternary epitope on intact virions ^26,51^. Cryo-EM showed that SIgN-3C cross-links E-protein dimers on DV2 at extracellular pH (8.0) and remains bound under acidic conditions (pH 6.5-5.0), where the number of bound Fabs increases from 120 to 180 per virion, and that this binding prevents fusion ^26^. Because cross-linking E dimers is expected to restrict the dimer-to-trimer rearrangements that underlie the pre-hemifusion steps, we anticipate that these antibodies would act on the early stages of our model, by increasing the non-fusing fraction, lowering k_1_, rather than on the transition from hemifusion to pore formation.

In ensemble hemifusion and poreformation assays, all antibodies except Ab17 and Ab17-Lala followed a biphasic increase in DiD (Figure S3A) and SRB (Figure S3B) fluorescence, respectively and lowered the extent of DV2 hemifusion as well as pore formation (Figure S3A and S3B). 3CH5, Ab6, and Ab8 reduced the amplitude of the fast hemifusion phase by ∼1.5-fold and slowed both kinetic phases (k_obs1-HF_ and k_obs2-HF_) by ∼2-fold (Table 1), whereas Ab10 had marginal effect (Table 1). In the presence of Ab17 and Ab17-Lala, hemifusion was monophasic, indicating loss of the fast pathway. In contrast, the slow phase (k_obs2-PF_) of pore formation was unaffected by any antibody (Table 1) while the amplitude of the fast phase as well as values of k_obs1-PF_ were decreased by ∼2- to 3-fold, indicating that these antibodies are marginally or not affecting the intrinsic kinetics of pore formation, but instead primarily reduce the fraction of particles proceeding through the fast pathway. Consistent with its lower neutralization potency, Ab10 had only a minor effect on both hemifusion and pore-formation kinetics (Table 1).

Similarly, the distribution of waiting times between acidification and DiD dequenching for individual DV2 particles in presence of these antibodies showed an increase from an average of ∼85 s to the range of 130-190 s (Figure 3C, S4 (A-F) and Table 2), except for less potent Ab10. In addition, all antibodies lowered the extent of hemifusion at 300 s from ∼18% for DV2 alone to ∼7.5-16% (Figure 3A), indicating that a smaller fraction of DV2 particles undergoes hemifusion in the presence of antibodies. The slowing was confined to complex 1: its characteristic hemifusion time increased from 78 ± 1 s to 110-120 s (87 ± 3 s for Ab10) and its transition rate (t_1_) fell ∼3-fold (marginal change for Ab10), whereas both the time (207-218 s) and transition rate (t_2_) of complex 2 remained similar to that of DV2 (Table 2). Ab17 and Ab17-Lala also redistributed the population so that ∼80% of hemifusing particles proceeded through the slow complex, in agreement with the loss of the fast phase in ensemble conditions (Figure S3). Ab17 and Ab17-Lala behaved similarly in all measurements, indicating that the inhibition does not depend on Fc effector function. In addition to slowing hemifusion, the antibodies increased the fraction of docked DV2 particles that did not hemifuse within the observation time, probably due to the presence of off-pathway (non-fusing) population. For DV2 alone, ∼18% of the ∼5600 docked particles hemifused within 300 s (∼1000 events), leaving ∼82% non-fusing. In the presence of antibodies, the hemifused fraction at 300 s decreased to ∼7-16% (Figure 3A), which raises the non-fusing fraction to ∼84-93%, with the largest increase for Ab17. It might be possible for Ab17 and Ab17Lala, where ∼80% of fusing particles proceed through the slow complex (characteristic time ∼210 s; Table 2), part of the apparent increase may reflect events that would occur after the observation window of 300 seconds. These observations indicate that the antibodies also trap particles in a non-productive state instead of only delaying fusion. We observed that single-particle analysis resolved the inhibitory effect of these antibodies on the pre-hemifusion steps (Figure 2C, S5 and Table 2). All antibodies decreased the interconversion rate k_1_ between pre-hemifusion states (Figure S5) by ∼2- to 6-fold with Ab10 least effective (1.8-fold) (Table 2). The effect of antibodies does not simply reduce the probability of completing each of the N ≈ 3 pre-hemifusion interconversions through kinetic competition with an unchanged off-pathway rate; instead, they appear to remove a subset of particles from the productive hemifusion early on and slow the remaining particles. Ab10 allowed partial recovery of the fusion-competent state and had the smallest effect on both k_1_ and the hemifused fraction. This is consistent with the per-virus models in which a pH-independent off-pathway state competes with productive activation ^17,21,22^, and with the observation that antibody occupancy of only a fraction of the E proteins is sufficient to block fusion of an infective dengue particle ^10^.

Since k_1_ reports the rate of interconversion between pre-hemifusion morphologies, we investigated whether the antibodies alter the conformational dynamics of the virion, using time-resolved FRET on DV2 labeled with a donor on the E protein and an acceptor in the lipid bilayer (Figure 3D and Table S2; ^23,24,29^). In this essay, a longer donor lifetime indicates a larger E-protein-to-membrane distance. Without antibody, the average donor lifetime increased from ∼2.4 ns at 25°C to ∼3.0 ns at 37°C (expansion; Figure 3D transition from inset 1 to inset 2) and returned to ∼2.45 ns upon cooling to 25°C (contraction; Figure 3D inset 3), showing that DV2 interconverts reversibly between compact (Figure 3D inset 1) and expanded states in the presence of divalent ions ^23^. In the presence of 3CH5, Ab6, Ab8, Ab17, and Ab17-Lala, the lifetime remained at ∼3.05-3.1 ns after cooling to 25°C, indicating that antibody-bound virions are trapped in the expanded state, whereas Ab10 allowed only partial recovery (∼2.8 ns) (Figure 3D and Table S2). Together, these results indicate that the antibodies inhibit DV2 fusion by suppressing the conformational interconversions that precede hemifusion (reduced k_1_ and slowing the fast complex 1), rather than by blocking pore formation, which is unaffected (unchanged k_obs2-PF_). This is consistent with antibodies that cross-link E-protein dimers and prevent fusion, as shown by cryo-EM for SIgN-3C ^26^, and with the view that DV2 infectivity is tied to E-protein dynamics ^23^.

### The four-stage unified kinetic model and its perturbation by antibodies

The ensemble and single-particle analyses describe the same process at different resolutions. The bulk DiD signal is the population average of individual dequenching events and therefore corresponds to the cumulative distribution of single-particle waiting times scaled by the hemifusion extent ^10,13^. An N-step sequential process (Equation 3) produces a cumulative curve with a short lag followed by saturation, which in ensemble measurements with finite mixing time is described by apparent rate constants. The two kinetic phases of the ensemble data (k_obs1_ and k_obs2_) are therefore consistent with the two DV2/LEM complexes resolved in the single-particle CDF, with amplitudes matching the fractions of fusing particles in each complex, whereas the incomplete plateau corresponds to the non-fusing fraction. The fitted number of steps (N ≈ 3) is consistent with the requirement for several E-protein trimers to engage the target membrane before hemifusion ^11,13^. In per-virus kinetic models of flavivirus fusion, the off-pathway state is pH-independent and competes with the pH-dependent activation steps preceding hemifusion ^17,21,22^; if this competition applies at each step, a decrease in k_1_ at higher pH (>pH 5.3) lowers both the apparent rate and the extent of hemifusion, as observed (Figure 1A panel III, S1A; Table 1). Finally, pore formation behaves as a single rate-limiting step following hemifusion ^13^, consistent with the exponentially distributed lag times (Figure 1G) and the lower k_obs2-PF_ (Table 1). Together, our data support a four-stage fusion mechanism in which DV2/LEM complexes partition between (i) a non-fusing (off-pathway) population and (ii) hemifusion-competent pre-hemifusion states, (iii) those in hemifusion-competent states proceed along the fast and slow pathways and (iv) open a pore from the hemifused state in a single rate-limiting step, so that the ensemble pore-formation SRB fluorescence signal, which integrates stages (iii) and (iv), has a lower k_obs2-PF_ than hemifusion (Figure 4 and Table 1). Interestingly, ∼18-20% of the hemifusion-competent DV2 fraction is similar to the ∼15-20% of DV2 particles that undergo large-scale E-protein conformational changes on heating (Figure 3D panel 2) ^23,29^, consistent with the idea that only a subpopulation of virions can traverse the pre-hemifusion states, although this similarity is correlative and the two measurements used different triggers.

**Figure 4:**
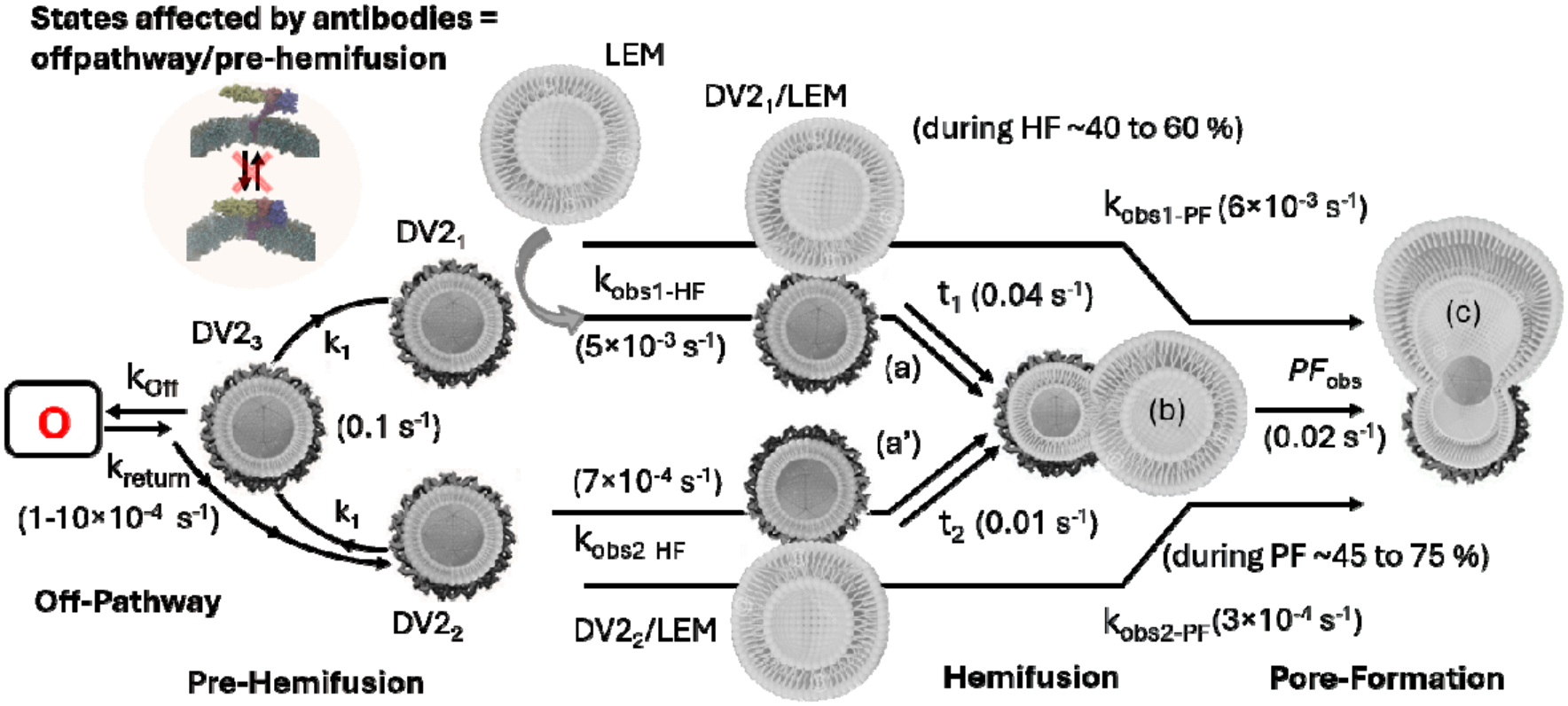
Proposed unified kinetic model for DV2 fusion and effect of different monoclonal antibodies. The proposed unified kinetic model partition between (i) a non-fusing (off-pathway) population and (ii) hemifusion-competent pre-hemifusion states, (iii) proceed from the competent states to hemifusion along fast and slow pathways, and (iv) open a pore from the hemifused state in a single rate-limiting step. DV2 passes through three sequential conformational transitions (DV_1_ → DV_3_ → DV_2_) between pre-hemifusion states with rate constant k_1_ = 0.1 ± 0.01 s^-1^ (Orange region), whereas particles diverted from this sequence form the slowly reversible off-pathway population. Two parallel hemifusion pathways (a and a′), characterized by distinct observed rate constants (k_obs1-HF_ and k_obs2-HF_), generate two kinetically distinct DV2/LEM complexes (DV2_1_/LEM and DV2_2_/LEM). These complexes arise from the hemifusion-competent DV2 populations (DV2_1_ and DV2_2_), originating from either slowly interconverting or reversible off-pathway states. These complexes transition into the hemifused state (b) with rates t_1_ and t_2_, respectively (blue region); t_1_ accounts for ∼60-80% of hemifusing particles. The hemifused intermediate then shares a comman pathway (b) and proceeds to the pore-formation state (c; green region) with rate constant Pf_obs_. Antibodies inhibit fusion by conformationally locking E-protein molecules, lowering k_1_, increasing the non-fusing fraction along the off-pathway. The unified model accounts for the stages left unresolved by earlier linear and off-pathway models of flavivirus maturation.

Next, the arrested contraction resembles the behavior of antibody 2D22, which binds across E-protein dimers ^52^ and locks the large-scale conformational flexibility of domain III of E protein in both the smooth and bumpy forms of DV2 ^23,29^ and indicates that the antibodies restrict the reversibility of E-protein conformational changes rather than expansion itself (Figure 3D panel 1). Since smooth and bumpy DV2 are similarly infectious, and the loss of infectivity of heat-treated DV2 correlates with reduced E-protein intrinsic dynamics rather than with a specific morphology ^23,29^, the lack of contraction shows the reduced E-protein flexibility and not that the expanded form is itself non-fusogenic. Reduced flexibility may restrict the interconversions between pre-hemifusion states, as reflected by the 1.8- to 6.2-fold lower k_1_, although temperature-induced and pH-triggered transitions need not be identical. By deploying a simple model in which each of the N = 3 interconversions competes with an unchanged off-pathway rate (Figure S2C; M2 Model), it can be analyzed whether the lowering of k_1_ alone can explain the reduced hemifusion extent (Figure 3A, 3SA, Table 1 and 2). The 3.8- to 6.2-fold lower k_1_ of most antibodies would reduce the hemifused fraction to ∼0.5-1.6% (Figure 2D black trace), and the 1.8-fold lower k_1_ of Ab10 to ∼7%, whereas the observed fractions were 7.5-16% (Figure S2D; grey area). The predicted decrease in the hemifusion fraction approaches the observed antibody-associated fractions of 7.5-16% (Figure 3A, 3SA, Table 1 and 2) only when the off-pathway rate (k_off_) competes with one of the three pre-hemifusion interconversions (N = 3) (Figure S2C; M1 Model) (Figure S2D). The antibodies therefore do not appear to act only by slowing productive steps against a constant off-pathway rate but may also remove a subpopulation of particles from the productive sequence or change k_off_ or N (Figure 4 and S5). This is consistent with per-virus models of flavivirus fusion in which an off-pathway state competes with productive activation (Figure 4), and in Zika virus, is pH-independent ^17,21,22^. It is also consistent with the multi-state conformational landscape of the DV2 E protein, whose stretched-exponential FRET-FCS dynamics (β ≈ 0.5) indicate more than two conformational states ^23^. We therefore propose that the monoclonal antibodies increase the off-pathway fraction by locking a subpopulation of DV2 particles into non-flexible conformations, in addition to slowing the pre-hemifusion interconversions of the remaining particles. This agrees with structural evidence that antibody 2D22 locks two-thirds or all of the E-protein dimers on the dengue virus surface, depending on the strain ^23,24,29,52^. Our results extend the multiple-hit model of flavivirus neutralization ^52–56^, in which virions are neutralized when engaged by antibodies above a stoichiometric threshold, by adding a kinetic readout (k_1_, N, off-pathway fraction) of how bound antibodies block fusion. In summary, our unified model accounts for the stages left unresolved by earlier linear and off-pathway models of flavivirus fusion ^17,21,22^ by assigning kinetic parameters to each stage of dengue virus fusion and offers a route to potent, mechanism-defined dengue antibodies.

## Supporting information

Supplementary Part

## Data availability declaration

All data supporting the findings of this study are available within the article and its Supplementary Information files, or are available from the authors upon request.

## REFERENCES

1. Modis, Y., Ogata, S., Clements, D. & Harrison, S.C. Structure of the dengue virus envelope protein after membrane fusion. Nature 427, 313–9 (2004).

2. Zhang, X., Sun, L. & Rossmann, M.G. Temperature dependent conformational change of dengue virus. Curr Opin Virol 12, 109–12 (2015).

3. Zhang, X. et al. Structure of acidic pH dengue virus showing the fusogenic glycoprotein trimers. J Virol 89, 743–50 (2015).

4. Klein, D.E., Choi, J.L. & Harrison, S.C. Structure of a dengue virus envelope protein late-stage fusion intermediate. J Virol 87, 2287–93 (2013).

5. Chernomordik, L.V. & Kozlov, M.M. Protein-lipid interplay in fusion and fission of biological membranes. Annu Rev Biochem 72, 175–207 (2003).

6. Rand, R.P. & Parsegian, V.A. Physical force considerations in model and biological membranes. Can J Biochem Cell Biol 62, 752–9 (1984).

7. Kasson, P.M., Kelley, N.W., Singhal, N., Vrljic, M., Brunger, A.T. & Pande, V.S. Ensemble molecular dynamics yields submillisecond kinetics and intermediates of membrane fusion. Proc Natl Acad Sci U S A 103, 11916–21 (2006).

8. Chanturiya, A.N. Fast two dimensional computer simulation of bilayer hemifusion. J Biomol Struct Dyn 15, 547–53 (1997).

9. Cervantes, M., Hess, T., Morbioli, G.G., Sengar, A. & Kasson, P.M. The ACE2 receptor accelerates but is not biochemically required for SARS-CoV-2 membrane fusion. Chem Sci 14, 6997–7004 (2023).

10. Chao, L.H. et al. How small-molecule inhibitors of dengue-virus infection interfere with viral membrane fusion. Elife 7(2018).

11. Chao, L.H., Klein, D.E., Schmidt, A.G., Pena, J.M. & Harrison, S.C. Sequential conformational rearrangements in flavivirus membrane fusion. Elife 3, e04389 (2014).

12. Costello, D.A. et al. Influenza virus-membrane fusion triggered by proton uncaging for single particle studies of fusion kinetics. Anal Chem 84, 8480–9 (2012).

13. Floyd, D.L., Ragains, J.R., Skehel, J.J., Harrison, S.C. & van Oijen, A.M. Single-particle kinetics of influenza virus membrane fusion. Proc Natl Acad Sci U S A 105, 15382–7 (2008).

14. Ivanovic, T., Choi, J.L., Whelan, S.P., van Oijen, A.M. & Harrison, S.C. Influenza-virus membrane fusion by cooperative fold-back of stochastically induced hemagglutinin intermediates. Elife 2, e00333 (2013).

15. Kim, I.S. et al. Mechanism of membrane fusion induced by vesicular stomatitis virus G protein. Proc Natl Acad Sci U S A 114, E28–E36 (2017).

16. Otterstrom, J.J. et al. Relating influenza virus membrane fusion kinetics to stoichiometry of neutralizing antibodies at the single-particle level. Proc Natl Acad Sci U S A 111, E5143–8 (2014).

17. Rawle, R.J., Webster, E.R., Jelen, M., Kasson, P.M. & Boxer, S.G. pH Dependence of Zika Membrane Fusion Kinetics Reveals an Off-Pathway State. ACS Cent Sci 4, 1503–1510 (2018).

18. Yang, S.T., Kiessling, V., Simmons, J.A., White, J.M. & Tamm, L.K. HIV gp41-mediated membrane fusion occurs at edges of cholesterol-rich lipid domains. Nat Chem Biol 11, 424–31 (2015).

19. Yang, S.T., Kreutzberger, A.J.B., Kiessling, V., Ganser-Pornillos, B.K., White, J.M. & Tamm, L.K. HIV virions sense plasma membrane heterogeneity for cell entry. Sci Adv 3, e1700338 (2017).

20. Zaitseva, E., Yang, S.T., Melikov, K., Pourmal, S. & Chernomordik, L.V. Dengue virus ensures its fusion in late endosomes using compartment-specific lipids. PLoS Pathog 6, e1001131 (2010).

21. Anika, T.K. et al. Single VLP lipid-mixing measurements confirm off-pathway state in dengue virus fusion mechanism. Biophys J (2025).

22. Park, A., Graceffa, O. & Rawle, R.J. Kinetic Modeling of West Nile Virus Fusion Indicates an Off-Pathway State. ACS Infect Dis 6, 3260–3268 (2020).

23. Sharma, K.K. et al. Infectivity of Dengue Virus Serotypes 1 and 2 Is Correlated with E-Protein Intrinsic Dynamics but Not to Envelope Conformations. Structure 27, 618–630 e4 (2019).

24. Sharma, K.K., Marzinek, J.K., Tantirimudalige, S.N., Bond, P.J. & Wohland, T. Single-molecule studies of flavivirus envelope dynamics: Experiment and computation. Prog Biophys Mol Biol 143, 38–51 (2019).

25. Lim, X.X. et al. Human antibody C10 neutralizes by diminishing Zika but enhancing dengue virus dynamics. Cell 184, 6067–6080 e13 (2021).

26. Zhang, S. et al. A Human Antibody Neutralizes Different Flaviviruses by Using Different Mechanisms. Cell Rep 31, 107584 (2020).

27. Zhang, S. et al. Neutralization mechanism of a highly potent antibody against Zika virus. Nat Commun 7, 13679 (2016).

28. Fibriansah, G. et al. Structural changes in dengue virus when exposed to a temperature of 37 degrees C. J Virol 87, 7585–92 (2013).

29. Lim, X.X. et al. Conformational changes in intact dengue virus reveal serotype-specific expansion. Nat Commun 8, 14339 (2017).

30. Tan, J.L. & Lok, S.M. Dengue virus purification and sample preparation for cryo-electron microscopy. Methods Mol Biol 1138, 41–52 (2014).

31. Xu, Z. et al. Generation of Monoclonal Antibodies against Ag85A Antigen of Mycobacterium tuberculosis and Application in a Competitive ELISA for Serodiagnosis of Bovine Tuberculosis. Front Vet Sci 4, 107 (2017).

32. Lam, A. et al. Single-virus assay reveals membrane determinants and mechanistic features of Sendai virus binding. Biophys J 121, 956–965 (2022).

33. Olson, F., Hunt, C.A., Szoka, F.C., Vail, W.J. & Papahadjopoulos, D. Preparation of liposomes of defined size distribution by extrusion through polycarbonate membranes. Biochim Biophys Acta 557, 9–23 (1979).

34. Hohlbein, J., Craggs, T.D. & Cordes, T. Alternating-laser excitation: single-molecule FRET and beyond. Chem Soc Rev 43, 1156–71 (2014).

35. Kapanidis, A.N., Lee, N.K., Laurence, T.A., Doose, S., Margeat, E. & Weiss, S. Fluorescence-aided molecule sorting: analysis of structure and interactions by alternating-laser excitation of single molecules. Proc Natl Acad Sci U S A 101, 8936–41 (2004).

36. Yong, X.E., Raghuvamsi, P.V., Anand, G.S., Wohland, T. & Sharma, K.K. Dengue virus strain 2 capsid protein switches the annealing pathway and reduces intrinsic dynamics of the conserved 5’ untranslated region. RNA Biol 18, 718–731 (2021).

37. Yong, X.E., Palur, V.R., Anand, G.S., Wohland, T. & Sharma, K.K. Dengue virus 2 capsid protein chaperones the strand displacement of 5’-3’ cyclization sequences. Nucleic Acids Res 49, 5832–5844 (2021).

38. Sharma, K.K., Przybilla, F., Restle, T., Godet, J. & Mely, Y. FRET-based assay to screen inhibitors of HIV-1 reverse transcriptase and nucleocapsid protein. Nucleic Acids Res 44, e74 (2016).

39. Sharma, K.K. et al. Analysis of the RNA chaperoning activity of the hepatitis C virus core protein on the conserved 3’X region of the viral genome. Nucleic Acids Res 40, 2540–53 (2012).

40. Sharma, K. et al. Kinetic analysis of the nucleic acid chaperone activity of the hepatitis C virus core protein. Nucleic Acids Res 38, 3632–42 (2010).

41. Zhang, X., Sheng, J., Plevka, P., Kuhn, R.J., Diamond, M.S. & Rossmann, M.G. Dengue structure differs at the temperatures of its human and mosquito hosts. Proc Natl Acad Sci U S A 110, 6795–9 (2013).

42. Plevka, P. et al. Maturation of flaviviruses starts from one or more icosahedrally independent nucleation centres. EMBO Rep 12, 602–6 (2011).

43. Junjhon, J. et al. Influence of pr-M cleavage on the heterogeneity of extracellular dengue virus particles. J Virol 84, 8353–8 (2010).

44. Rawle, R.J., Boxer, S.G. & Kasson, P.M. Disentangling Viral Membrane Fusion from Receptor Binding Using Synthetic DNA-Lipid Conjugates. Biophys J 111, 123–31 (2016).

45. Pabis, A., Rawle, R.J. & Kasson, P.M. Influenza hemagglutinin drives viral entry via two sequential intramembrane mechanisms. Proc Natl Acad Sci U S A 117, 7200–7207 (2020).

46. Mannsverk, S., Villamil Giraldo, A.M. & Kasson, P.M. Influenza Virus Membrane Fusion Is Promoted by the Endosome-Resident Phospholipid Bis(monoacylglycero)phosphate. J Phys Chem B 126, 10445–10451 (2022).

47. Feller, W. An Introduction to Probability Theory and Its Applications, (John Wiley & Sons, 1968).

48. Schanzer, J.M. et al. XGFR*, a novel affinity-matured bispecific antibody targeting IGF-1R and EGFR with combined signaling inhibition and enhanced immune activation for the treatment of pancreatic cancer. MAbs 8, 811–27 (2016).

49. Mozdzanowska, K., Feng, J. & Gerhard, W. Virus-neutralizing activity mediated by the Fab fragment of a hemagglutinin-specific antibody is sufficient for the resolution of influenza virus infection in SCID mice. J Virol 77, 8322–8 (2003).

50. Hessell, A.J. et al. Fc receptor but not complement binding is important in antibody protection against HIV. Nature 449, 101–4 (2007).

51. Xu, M. et al. A potent neutralizing antibody with therapeutic potential against all four serotypes of dengue virus. NPJ Vaccines 2, 2 (2017).

52. Fibriansah, G., et al. DENGUE VIRUS. Cryo-EM structure of an antibody that neutralizes dengue virus type 2 by locking E protein dimers. Science 349, 88–91 (2015).

53. Pierson, T.C. et al. The stoichiometry of antibody-mediated neutralization and enhancement of West Nile virus infection. Cell Host Microbe 1, 135–45 (2007).

54. Pierson, T.C. & Diamond, M.S. A game of numbers: the stoichiometry of antibody-mediated neutralization of flavivirus infection. Prog Mol Biol Transl Sci 129, 141–66 (2015).

55. Dowd, K.A. & Pierson, T.C. Antibody-mediated neutralization of flaviviruses: a reductionist view. Virology 411, 306–15 (2011).

56. Dowd, K.A., Jost, C.A., Durbin, A.P., Whitehead, S.S. & Pierson, T.C. A dynamic landscape for antibody binding modulates antibody-mediated neutralization of West Nile virus. PLoS Pathog 7, e1002111 (2011).

