## Supplementary Part for "Antibodies arrest dengue virus serotype 2 fusion at the pre-hemifusion stage: Insights from a unified kinetic model"

*To whom correspondence should be addressed: Kamal K. Sharma, Tel: +65 82906620; Email: [dbskks@nus.edu.sg](mailto:dbskks@nus.edu.sg) or Thorsten Wohland. Tel: +65 65161248; Email: [twohland@nus.edu.sg](mailto:twohland@nus.edu.sg).

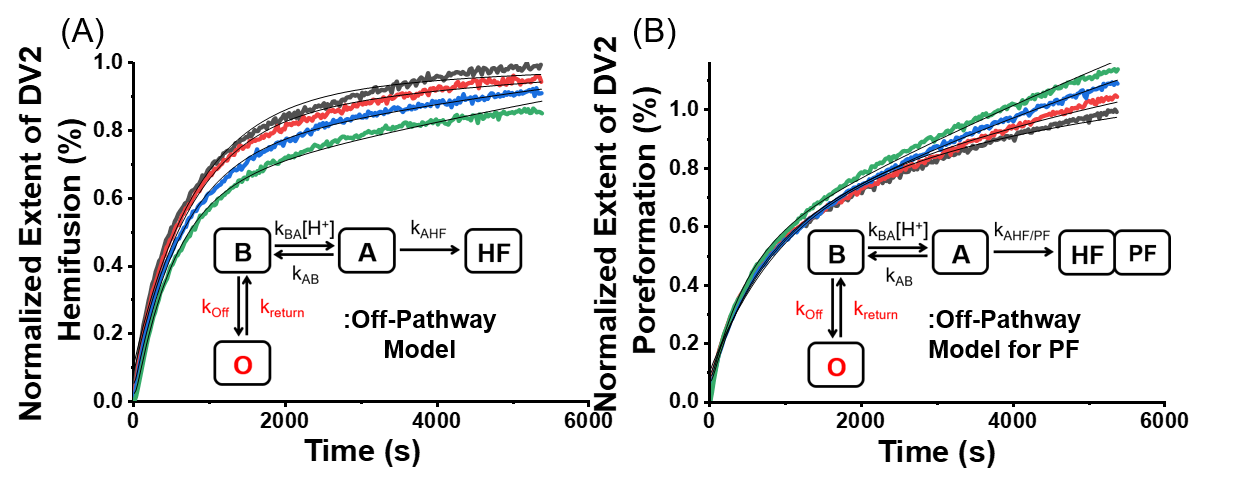
**Figure S1: pH dependence of ensemble hemifusion and pore formation, and the off-pathway model.** **(A and B)** The extent of hemifusion **(Figure 1; Panel III)** and pore formation **(Figure 1; Panel IV)** normalized to the respective extent of DV2 fusion at pH 5.0 (black trace), overlaid with fits of the off-pathway model (thin black lines; insets). In the model, the bound state B interconverts with the activated state A (rate constants k_BA_[H⁺] and k_AB_), A proceeds to hemifusion (HF) with k_AHF_ **(A)** or to combined state of hemifusion and pore formation (PF) as one lumped step with k_AHF/PF_ **(B)**, and B interconverts reversibly with the off-pathway state O (k_off_ and k_return_; red). The fitted values obtained by using different models are provided in Table S1.

**Kinetic modeling of pH-dependent off-pathway fusion kinetics**

**Model Description:**

Hemifusion and pore-formation kinetics were modeled using a four-state "per-particle" kinetic scheme (Figure S1A inset and S1B inset), adapted from the off-pathway fusion mechanism previously described for West Nile virus, Zika virus, and dengue virus like particles (VLPs) ^1-3^. At the onset of the low-pH trigger (t = 0), all particles are assigned to a bound, pre-activation state (State B). From State B, particles may follow one of two competing routes: (i) pH-dependent activation to an intermediate state (State A), which subsequently and irreversibly converts to the hemi-fused state (State HF) (Figure S1A inset)/pore-formed state (State HF-PF) (Figure S1B inset); or (ii) transition to an off-pathway state (State O), which does not lead directly to fusion/pore-formation but from which particles may slowly return to state B. This branching between the productive activation step and the off-pathway state provides the mechanistic basis for a fusion extent that decreases with increasing pH while the shape of the fusion kinetics remains comparatively pH-insensitive. This form ties the pH-activation and off-pathway equilibria to a single underlying acid-dissociation constant (pKa) while allowing the forward activation rate (B🡪A) to scale directly with proton concentration, consistent with a protonation-driven conformational trigger. The time evolution of the population fractions B(t), A(t), O(t), and HF(t)/HF-PF(t) is governed by the coupled ordinary differential equations:

$$\frac{dB}{dt}={-k}_{BA}\left[ H^{+} \right]*B+k_{AB}*A-k_{off}*B+k_{return}*O$$

$$\frac{dA}{dt}=k_{BA}\left[ H^{+} \right]*B-k_{AB}*A-k_{AHF or AHF/PF}*A$$

$$\frac{dO}{dt}=k_{off}*B-k_{return}*O$$

$$\frac{dHF}{dt}or \frac{dHFPF}{dt}=k_{AHF or AHF/PF}*A$$

with initial conditions B(0) = 1, A(0) = O(0) = HF(0) = 0, reflecting the assumption that all particles are in the bound, pre-activation state at the moment of the pH drop. Because k_AB_ returns population to B rather than removing it from the system, HF/HF-PF is the only true sink and total population (B + A + O + HF or HF-PF) is conserved throughout the simulation.

**Global fitting across pH conditions**

Datasets collected at multiple pH values were fit simultaneously in a single global optimization. The rate constants k_BA_, k_off_, k_AHF or AHF/PF_, and k_return_, together with the fixed pKa, were shared as single global parameters across all pH conditions; only the proton concentration [H⁺] entering the k_BA_*[H⁺] term varied between datasets, according to each dataset's experimental pH. This constraint reflects the assumption that the underlying rate constants are intrinsic properties of the fusion protein and are not themselves pH-dependent, with pH-dependence entering the model exclusively through the protonation-driven activation step.

Each fluorescence trace was baseline-subtracted using its own pre-triggering fluorescence level and then scaled by a common normalization factor derived from a single reference dataset (the lowest-pH condition) (Figure 1A panel III and panel IV). This common-reference normalization was used in place of independently rescaling each trace to span the same [0, 1] range, because independent per-dataset normalization would force every condition to reach an identical final plateau by construction, discarding the pH-dependent fusion extent that is central to distinguishing an off-pathway mechanism from the linear pathway (no off-pathway branch):

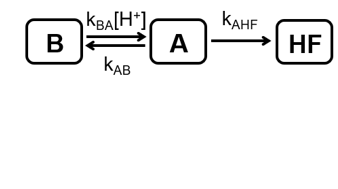
Scheme 1
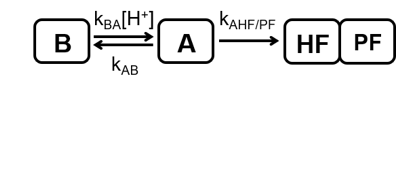
 Scheme 2

A per-dataset amplitude and offset (amp_i, offset_i) were retained as free parameters to account for residual differences in absolute fluorescence scale between channels:

Y_i(t) = offset_i + amp_i * HF_i(t)

For each trial parameter set, the ordinary differential equations (ODE) system was numerically integrated (explicit Runge-Kutta, 4th/5th order; relative tolerance 10^-6^, absolute tolerance 10^-9^) at the experimental time points of each dataset, and the resulting HF(t) or HF-PF(t) trajectory was combined with that dataset's amplitude and offset to generate a predicted fluorescence trace. Best-fit parameters were obtained by nonlinear least-squares minimization of the residuals between predicted and observed normalized fluorescence across all datasets simultaneously. The fitted parameters obtained from hemifusion (Figure S1A) and pore-formation (Figure S1B) kinetics for both the off-pathway and the linear pathway (Scheme 1 and 2) are provided in Table S1.

**Table S1: Kinetic parameters obtained from fitting data in figure S1 using different fusion pathways.**

| **Kinetic Rates** | **Hemifusion**  **Off-pathway model** | **Hemifusion**  **Linear-pathway model** | **Hemifusion + Pore formation**  **Off-pathway model** | **Hemifusion + Pore formation**  **Linear-pathway model** | | **Hemifusion off-pathway model on Dengue VLPs ^4^** |
| --- | --- | --- | --- | --- | --- | --- |
| **k_BA_** | 2.8 × 10^4^ M^-1^s^-1^ | 2 × 10^5^ M^-1^s^-1^ | 2.4 × 10^4^ M^-1^s^-1^ | 1 × 10^6^ M^-1^s^-1^ | | 6.4 × 10^4^ M^-1^s^-1^ |
| **k_AB_** | 4.5 × 10^-3^ s^-1^ | 3 × 10^-2^ s^-1^ | 3.8 × 10^-3^ s^-1^ | 16 × 10^-2^ s^-1^ | | 1 × 10^-2^ s^-1^ |
| **K_off_** | 7.5 × 10^-3^ s^-1^ | - | 17 × 10^-3^ s^-1^ | - | | 200 × 10^-3^ s^-1^ |
| **k_A🡪HF/PF_** | 11 × 10^-4^ s^-1^ | 11 × 10^-4^ s^-1^ | 6.8 × 10^-4^ s^-1^ | 5.4 × 10^-4^ s^-1^ | | 240 × 10^-4^ s^-1^ |
| **K_return_** | 1.6 × 10^-4^ s^-1^ | - | 3.5 × 10^-4^ s^-1^ | - | | 10 × 10^-4^ s^-1^ |
| **pKa** | 6.8 | 6.8 | 6.8 | 6.8 | | 6.8 |
| **RSS** | 0.19373 | 0.45285 | 0.22879 | 0.75089 | |  |
| **k** | 12 | 10 | 13 | 11 | |  |
| **n** | 944 | 944 | 944 | 944 | |  |
| **AIC** | -7991.88 | -7194.35 | -7832.86 | -6714.98 | |  |
| **Model comparison (AIC): Relative likelihood of Linear-pathway model vs off-pathway model** | | | | | | |
|  | **ΔAIC (linear-off pathway)** | **Likelihood of linear model** | **ΔAIC (linear-off pathway)** | **Likelihood of linear model** |  | |
|  | 797.53 | 6.6 × 10^-174^ | 1117.89 | 1.8 × 10^-243^ | |  |

Where,

RSS = residual sum of squares - $\sum_{i} (\left. \hat{y}_{i}-y_{i}\left. ) \right.^{2} \right.$ over every point in every dataset, summed together.

k = number of free parameters in that model (shared rate constants + one amp and one offset per dataset).

n = total number of data points across all datasets (944 = 236 points × 4 pH conditions).

AIC = Akaike Information Criterion (AIC) calculated for ordinary least-squares fitting with the standard assumption of independent, normally distributed residuals by using:

$$\text{AIC}=n\ln\left( \frac{\text{RSS}}{n} \right)+2k$$

The off-pathway models provide 2.3-folds to 3.4-folds lower RSS than the linear-pathway model and is overwhelmingly preferred by Akaike Information Criterion (AIC) (relative likelihood (e^−ΔAIC/2^) of the linear model ~6.6 × 10^-174^ and ~1.8 × 10^-243^). However, because residuals from time courses are autocorrelated, ΔAIC indicates the strength of the preference rather than a literal probability. k_AHF_ is nearly identical between the two models, showing this rate is robustly determined regardless of whether the off-pathway branch is included.
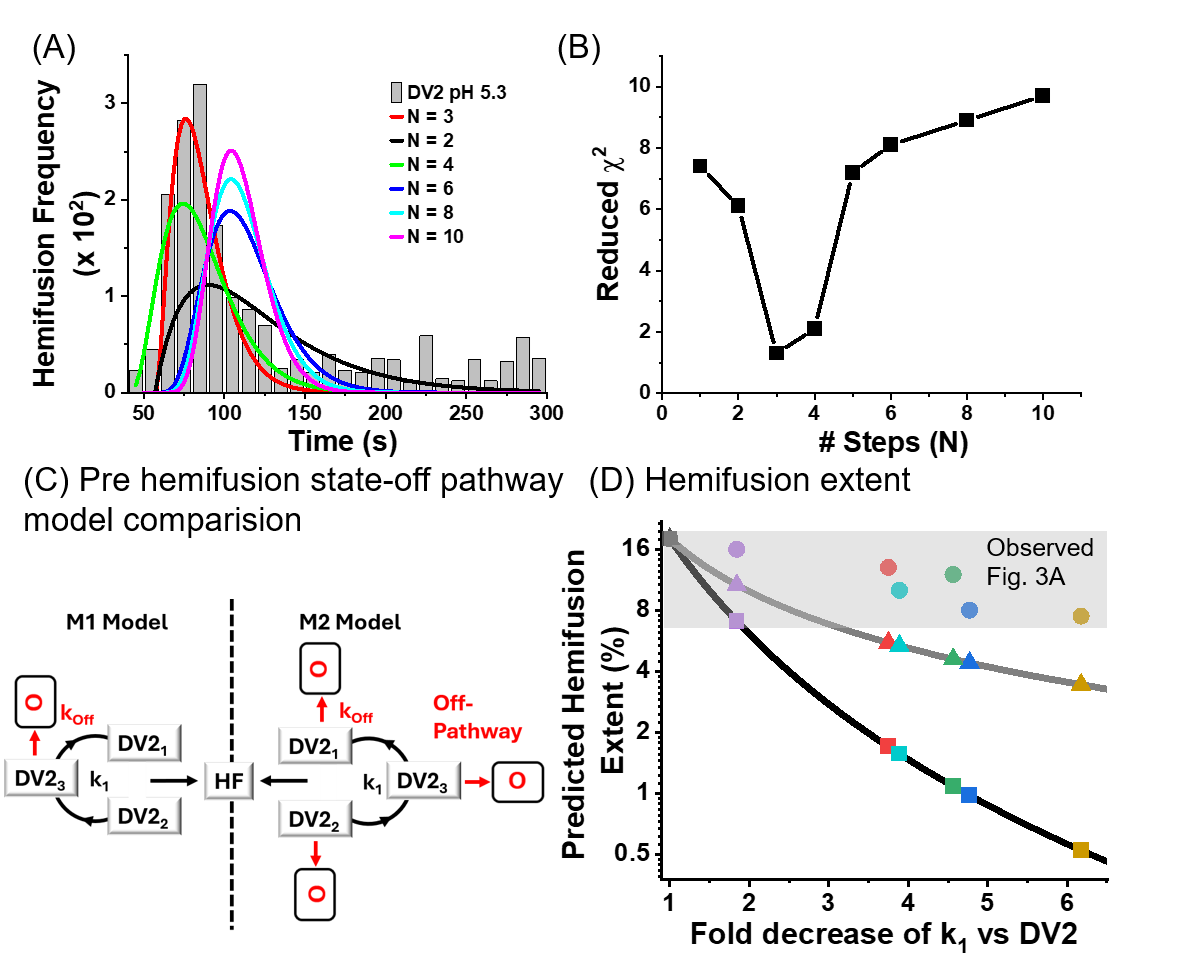

**Figure S2:** **Number of steps preceding DV2 hemifusion. (A)** Histogram of hemifusion frequency waiting times of individual DV2 particles at pH 5.3 (grey bars; n = 1008 events) with fits of a gamma distribution (Equation 3) in which the number of steps N was fixed at 2 (black), 3 (red), 4 (green), 6 (blue), 8 (cyan), or 10 (magenta) and k_1_ (and the floating onset time t₀) was the only free parameter. **(B)** Reduced χ² of the fits as a function of N (1, 2, 3, 4, 5, 6, 8, and 10), with a minimum at N = 3 (reduced χ² ≈ 1.3).

**Minimal kinetic models of monoclonal antibodies effect on extent of DV2 hemifusion. (C) Two Model variants:** Docked DV2 complexes pass through N = 3 sequential pre-hemifusion steps (DV2_2_ → DV2_3_ → DV2_1_) with rate constant k_1_, and a non-fusing (off-pathway) state is reached with rate constant k_off_ either from DV2_3_ only (M1 model: fraction reaching hemifusion = k_1_/(k_1_ + k_off_)) or from each of the three pre-hemifusion states (M2 model; fraction reaching hemifusion = [k_1_/(k_1_ + k_off_)]³). **(D)** Predicted hemifused fraction as a function of the fold decrease of k_1_ relative to that of DV2, with k_off_ held constant. Both model variants were calibrated to the DV2 value (18% hemifused taken from Figure 3A and Table 1), which gives k_off_ = 0.48 s^-1^ for model 1 (black line) and k_off_ = 0.081 s^-1^ for model 2 (grey line). Points are the antibody samples at their fitted k_1_ (Table 2), plotted on the model 1 (triangles) and model 2 (squares) curves, and the grey band is the range of hemifused fractions observed with antibodies at 300 s (7.5-16%, circles; taken from Figure 3A).

**Minimal kinetic Model description and comparison of off-pathway mechanisms in presence of antibodies**

To investigate whether the antibody-associated reduction in the fitted rate constant k_1_ could explain the reduced hemifusion extent (From 18% down to 7-16%), we considered two minimal kinetic models of the pre-hemifusion stage (Figure S2C). In both models, DV2 hemifusion progresses through three sequential morphologies (DV2_2_ → DV2_3_ → DV2_1_). Each productive transition occurs with rate constant k_1_, while diversion into an off-pathway state occurs with rate constant k_off_. For competing first order processes (Figure S2C), the probability of forward reaction at each susceptible step is $P=\frac{k_{1}}{k_{1}+k_{off}}$. When diversion to off-pathway is possible at each of the three independent transitions (N = 3), the predicted hemifusion fraction (extent) is:

$$P_{\mathrm{HF}}=\left( \frac{k_{1}}{k_{1}+k_{\mathrm{off}}} \right)^{3}$$

For DV2, the observed hemifusion fraction of ~18% (Figure 3A and Table 2) gives P = 0.565 and k_off_/k_1_ = 0.77. By keeping a constant k_off_ and decreasing the k_1_ like in the presence of antibodies (Table 2), the predicted hemifusion fraction declines rapidly because the effect of competing diversion is compounded across all three transitions (Figure S2D).

While, in the single-step off-pathway model, diversion is permitted at only one of the three transitions, while the other two transitions proceed productively to hemifusion (Figure S2C). The predicted hemifusion fraction is:

$$P_{\mathrm{HF}}=\frac{k_{1}}{k_{1}+k_{\mathrm{off}}}$$

Using the same DV2 baseline and if k_off_ remains unchanged, the predicted fraction for an x-fold reduction in k_1_, relative to DV2, becomes:

$$P_{\mathrm{HF}}\left( x \right)=\frac{0.18}{1+0.77\left( x-1 \right)}$$

This model predicts a more gradual decline in hemifusion extent than the three-step off-pathway model (Figure S2D). These predictions can be compared with the observed antibody-associated hemifusion fractions of 7.5-16%. This comparison indicates the dependance of the DV2 hemifusion on the pre-hemifusion transitions permitting off-pathway diversions. However, this comparison does not establish which mechanism is correct. Especially, a lower k_1_ alone, with an unchanged k_off_, may be insufficient to explain all antibody-associated hemifusion fractions.

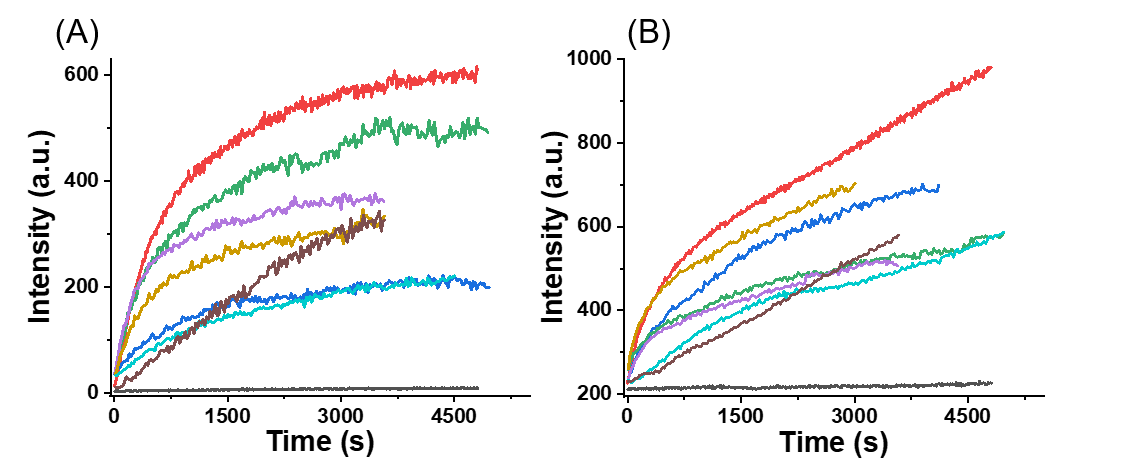

**Figure S3: Antibody neutralization of DV2 and effects on DV2/LEM hemifusion and pore formation.** DiD dequenching (hemifusion; **B**) and SRB release (pore formation; **C**) traces after acidification to pH 5.3 in ensemble conditions for 0.6 pM DV2 interacting with 750 pM in absence (red trace) or in the presence of 500 nM of 3CH5 (red trace), Ab6 (blue trace), Ab8 (green trace), Ab10 (purple trace), Ab17 (yellow trace) and Ab17-Lala (cyan trace), and at pH 8 used as control (grey trace).

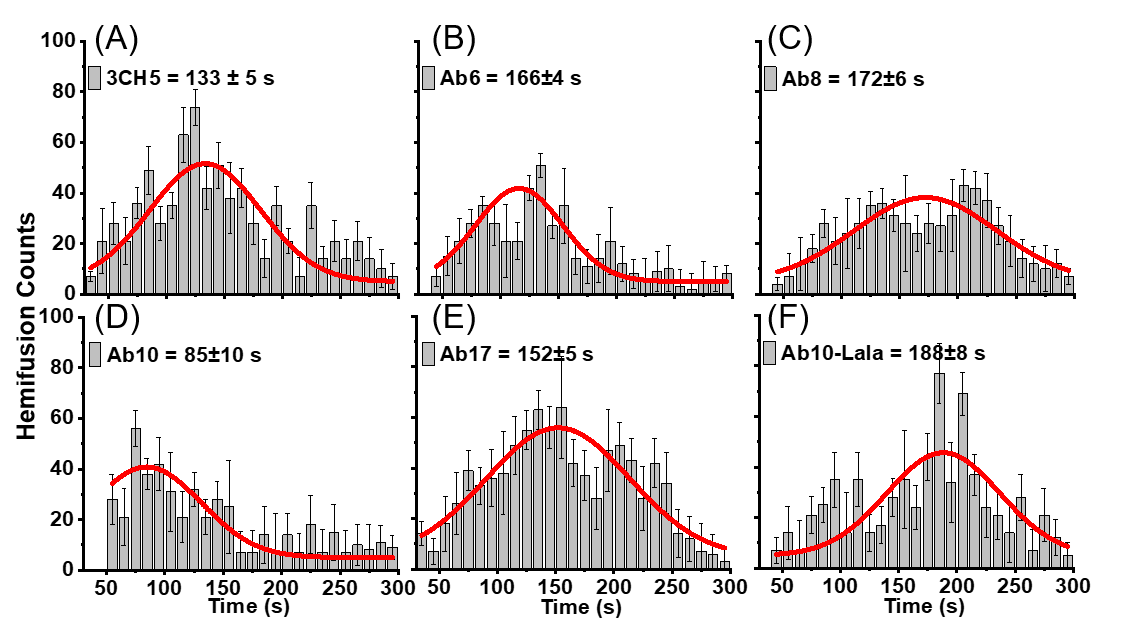

**Figure S4: Hemifusion time distributions of DV2 in the presence of 500 nM antibodies.** Histograms of single-particle hemifusion waiting times after acidification to pH 5.3 for DV2 pre-incubated with (A) 3CH5, (B) Ab6, (C) Ab8, (D) Ab10, (E) Ab17, and (F) Ab17-Lala. Red lines are gaussian fits, and the mean hemifusion time (± standard error of the fit) is given in each panel. Error bars show SD obtained from at least 3 different experiments.

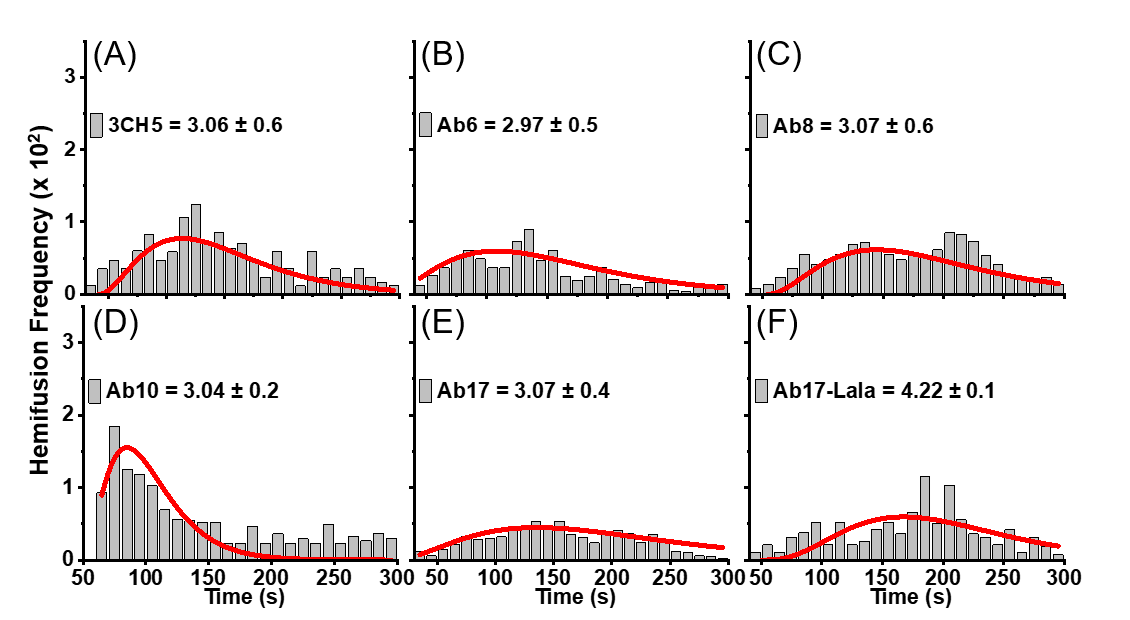

**Figure S5: Gamma-distribution analysis of DV2 hemifusion in the presence of 500 nM antibodies.** Hemifusion frequency waiting time distributions of DV2 preincubated with (A) 3CH5, (B) Ab6, (C) Ab8, (D) Ab10, (E) Ab17, and (F) Ab17-Lala, plotted as hemifusion frequency (×10^2^; normalization to that of DV2 in Figure 2) and fitted with a gamma distribution (red lines; Equation 3). The number of sequential steps N (± standard error of the fit) obtained from each fit is given in the panels.

**Table S2: kinetic parameter obtained for temperature dependent conformational dynamics of DV2 envelope in absence and presence of antibodies, using time-resolved FRET.**

|  | **Before Expansion at 25 ºC** | | | | | **Expansion at 37 ºC** | | | | | **After Expansion at 25 ºC** | | | | |
| --- | --- | --- | --- | --- | --- | --- | --- | --- | --- | --- | --- | --- | --- | --- | --- |
| **Sample** | **τ_avg_**  **(ns)** | **τ_1_**  **(ns)** | **α_1_**  **(%)** | **τ_2_**  **(ns)** | **α_2_**  **(%)** | **τ_avg_**  **(ns)** | **τ_1_**  **(ns)** | **α_1_**  **(%)** | **τ_2_**  **(ns)** | **α_2_**  **(%)** | **τ_avg_**  **(ns)** | **τ_1_**  **(ns)** | **α_1_**  **(%)** | **τ_2_**  **(ns)** | **α_2_**  **(%)** |
| **DV2_D_** | 3.4±0.04 |  |  |  |  | 3.43±0.05 |  |  |  |  | 3.41±0.04 |  |  |  |  |
| **DV2_D/A_** | 2.35±0.06 | 0.52±0.02 | 39±3 | 3.53±0.03 | 61±3 | 3.04±0.04 | 0.52±0.02 | 19±2 | 3.65±0.03 | 81±2 | 2.45±0.08 | 0.81±0.01 | 40±2 | 3.54±0.03 | 60±2 |
| **DV2_D/A_+3CH5** | 2.33±0.03 | 0.57±0.02 | 43±3 | 3.49±0.02 | 57±3 | 3.05±0.07 | 0.58±0.02 | 22±2 | 3.5±0.03 | 78±2 | 3.08±0.06 | 0.75±0.02 | 20±2 | 3.65±0.01 | 80±2 |
| **DV2_D/A_+Ab6** | 2.36±0.05 | 0.62±0.03 | 38±2 | 3.64±0.01 | 62±3 | 3.11±0.03 | 0.61±0.03 | 20±2 | 3.53±0.01 | 80±2 | 3.1±0.04 | 0.76±0.02 | 19±1 | 3.63±0.02 | 81±2 |
| **DV2_D/A_+Ab8** | 2.4±0.03 | 0.6±0.02 | 37±3 | 3.58±0.02 | 63±3 | 3.04±0.03 | 0.54±0.02 | 23±2 | 3.63±0.03 | 77±2 | 3.02±0.02 | 0.76±0.02 | 22±2 | 3.71±0.01 | 78±2 |
| **DV2_D/A_+Ab10** | 2.34±0.04 | 0.56±0.03 | 42±2 | 3.57±0.01 | 58±3 | 3.12±0.05 | 0.59±0.03 | 17±1 | 3.6±0.01 | 83±2 | 2.78±0.03 | 0.81±0.02 | 33±1 | 3.64±0.02 | 67±2 |
| **DV2_D/A_+Ab17** | 2.3±0.03 | 0.61±0.02 | 41±3 | 3.48±0.02 | 59±2 | 3.01±0.05 | 0.53±0.01 | 21±2 | 3.65±0.03 | 79±2 | 3.07±0.07 | 0.8±0.02 | 22±2 | 3.7±0.01 | 78±3 |
| **DV2_D/A_+Ab17-Lala** | 2.36±0.05 | 0.58±0.03 | 40±2 | 3.54±0.01 | 60±3 | 3.1±0.04 | 0.57±0.03 | 18±1 | 3.63±0.01 | 82±2 | 3.13±0.06 | 0.8±0.02 | 18±1 | 3.62±0.02 | 82±2 |

**References**

1.	Rawle, R.J., Webster, E.R., Jelen, M., Kasson, P.M. & Boxer, S.G. pH Dependence of Zika Membrane Fusion Kinetics Reveals an Off-Pathway State. *ACS Cent Sci* **4**, 1503-1510 (2018).

2.	Park, A., Graceffa, O. & Rawle, R.J. Kinetic Modeling of West Nile Virus Fusion Indicates an Off-Pathway State. *ACS Infect Dis* **6**, 3260-3268 (2020).

3.	Anika, T.K. et al. Single VLP lipid-mixing measurements confirm off-pathway state in dengue virus fusion mechanism. *Biophys J* (2025).

4.	Chao, L.H. et al. How small-molecule inhibitors of dengue-virus infection interfere with viral membrane fusion. *Elife* **7**(2018).
